# Antiviral T Cell-Targeted Immunotherapy for the Treatment of Long COVID

**DOI:** 10.64898/2026.12.04.771447

**Authors:** Swayam Prakash, Sweta Karan, Brian Timmerman, Delia F. Tifrea, Jeffrey B. Ulmer, James F. Young, Lbachir BenMohamed

**Affiliations:** Laboratory of Cellular and Molecular Immunology, Gavin Herbert Eye Institute, School of Medicine, University of California, Irvine, Irvine, CA 92697; Neurobiology and Behavioral Testing Core, School of Biological Sciences, University of California, Irvine, Irvine, CA 92697; Department of Pathology and Laboratory Medicine, School of Medicine, University of California, Irvine, Irvine, CA 92697; TechImmune, Inc., Irvine, CA 92697, USA

**Author notes:** Authors have contributed equally to this study (Swayam Prakash, Sweta Karan). Corresponding Author: Professor Lbachir BenMohamed, Laboratory of Cellular and Molecular Immunology, Gavin Herbert Eye Institute, School of Medicine, University of California Irvine, Hewitt Hall, Room 2032; 843 Health Sciences Road; Irvine, CA 92697-4390.

**Keywords:** Long COVID, SARS-CoV-2, COVID-19, Variants of concern, Tissue-Resident, CD4+ T cells, CD8+ T cells, memory, behavioral, cognitive, endurance, symptoms

## Abstract

Long COVID (LC) affects over 400 million people globally, yet no approved treatments exist. Persistent SARS-CoV-2 reservoirs in various tissues of LC patients are hypothesized to contribute to chronic inflammation and dysfunctional T cell responses. However, strategies to eliminate these reservoirs and reverse LC pathology remain lacking. Compared with age- and sex-matched recovered convalescent controls, LC patients had more virus-specific exhausted CD4⁺ and CD8⁺ T cells expressing PD-1, TIM-3, and TIGIT, and fewer functional CD4⁺ and CD8⁺ T cells expressing interferon-γ and Granzyme B. These T cells were reactive with viral proteins NSP-2, NSP-14, and Nucleoprotein. We developed a humanized hACE2 transgenic mouse LC model in which SARS-CoV-2 infection resulted in the appearance of virus-specific exhausted T cells, detection of persistent multi-organ viral RNA, and behavioral, cognitive, memory, and endurance deficits that mirror human LC disease. In this model, immunotherapy using mRNA/LNPs expressing NSP-2, NSP-14, and Nucleoprotein boosted virus-specific functional CD4⁺ and CD8⁺ T cell responses and reduced the frequency of virus-specific exhausted CD4⁺ and CD8⁺ T cells and was associated with a significant reduction in tissue viral RNA reservoirs and the reversal of LC-like symptoms. These findings identify T cell-targeted antiviral immunotherapy as a promising strategy for the treatment of patients with LC.

## INTRODUCTION

Long COVID (LC) is a chronic multisystem disorder affecting over 15 million individuals in the United States and 400 million worldwide, spanning all age groups and demographics ^1, 2, 3^. The main symptoms include dyspnea, cognitive impairment (“brain fog”), fatigue, anxiety, and depression ^4, 5, 6^. No approved treatments exist, and the annual global economic burden of LC is estimated to exceed $1 trillion ^7, 8^. Persistent SARS-CoV-2 reservoirs and viral RNA (vRNA) in multiple organs, including the gut and nervous system, are hypothesized to contribute to chronic inflammation and continuous antigenic stimulation, leading to the exhaustion of antiviral tissue-resident CD4⁺ and CD8⁺ T cells^9, 10, 11^. However, the anatomical distribution of these reservoirs, the antigenic targets and the precise T cell defects underlying LC remain incompletely defined^4^.

SARS-CoV-2-specific T cells remain detectable for up to four years post-infection and can be boosted by subsequent infection or vaccination ^1212^, suggesting that antigen-experienced T cell pools could be therapeutically harnessed to clear viral reservoirs and resolve chronic LC inflammation¹³. Consistent with this, exhausted T cell phenotypes in LC are not merely biomarkers but actionable determinants of post-acute sequelae, providing a strong rationale for T cell-targeted immunotherapy to enhance the function, breadth, magnitude, and durability of SARS-CoV-2-specific CD4⁺ and CD8⁺ T cell responses ^13^.

Several challenges complicate this approach: LC encompasses over 200 heterogeneous symptoms with incompletely understood pathophysiology^10^; the mechanisms associated with progression from acute infection to chronic LC in a subset of individuals remain unclear; clinical tools to diagnose persistent viral reservoirs and T cell dysfunction are difficult; and the protective T cell antigens preferentially targeted in individuals who resolve infection without developing LC have not been fully defined.

To address these gaps, we hypothesized that immunotherapy targeting non-Spike SARS-CoV-2 antigens could boost antiviral tissue-resident CD4⁺ and CD8⁺ T cells, clear persistent viral reservoirs, and reverse LC pathology¹¹. We identified three highly conserved antigens, NSP-2, NSP-14, and Nucleoprotein, that are preferentially targeted by protective memory T cells in recovered convalescent individuals ^5, 14, 15^. Recovered convalescent controls exhibited high frequencies of NSP-2-, NSP-14-, and Nucleoprotein-specific CD4⁺ and CD8⁺ T cells expressing tissue-homing and tissue-residency markers (CXCR3, CD69, CD49a, CD103, IL-7R) ^5, 14, 15, 16^, whereas LC patients showed abundant exhausted PD-1⁺, TIM-3⁺, TIGIT⁺ CD4⁺ and CD8⁺ T cells^5^. We used a humanized ACE2 (hACE2) transgenic mouse to develop a model that recapitulates the immunological, viral, cognitive, behavioral, and chronic fatigue manifestations of LC ^5, 15, 17, 18, 19, 20, 21^ ^22^. In this model, mRNA/LNP-based immunotherapy expressing NSP-2, NSP-14, and Nucleoprotein boosted functional tissue-resident CD4⁺ and CD8⁺ T cells, reduced viral RNA burden in tissues, and reversed behavioral, cognitive, memory, and physical symptoms.

Together, these findings, integrating immunological, viral, neurobiological, and behavioral approaches, support a model in which persistent SARS-CoV-2 reservoirs appear to drive T cell exhaustion and dysfunction, culminating in the multisystem deficits characteristic of LC ^23, 24, 25^. They further identify T cell-targeted immunotherapy as a promising strategy to restore antiviral immunity by tissue-resident T_RM_ cells, clear multi-organ viral reservoirs, and reverse LC sequelae.

## RESULTS

### T cell dysfunction in LC patients

Analyses showed that ten highly conserved non-Spike antigens (NSP-2, NSP-3, NSP-4, NSP-5-10, NSP-12, NSP-14, ORF7a/b, Membrane, Envelope, and Nucleoprotein) are recognized by T cells from COVID-19 patients ^5, 14, 15, 18^. The sequences of these proteins were then used to design and prepare mRNA/LNPs expressing each protein, and the resulting vaccines were tested for immunogenicity and protective efficacy against several SARS-CoV-2 variants and sub-variants of concern in animal models of COVID-19. These studies revealed that three of these T cell antigens, NSP-2, NSP-14, and Nucleoprotein, are highly immunogenic and protective against SARS-CoV-2 infection ^5, 14, 15, 18, 26, 27^.

We compared the frequency and phenotypes of NSP-2-, NSP-14-, and Nucleoprotein-specific CD4⁺ and CD8⁺ T cells from patients with a broad range of LC phenotypes (*n* = 56; **Table S1**) and from Recovered Convalescent (RC) COVID-19 individuals, who cleared acute infection and did not progress to LC (*n* = 33). As shown in **Fig. 1**, the frequencies of antigen-specific IFN-γ- and GzmB-producing CD4^+^ and CD8^+^ T cells were significantly higher in RC individuals than in LC patients, consistent with other reports ^16, 28^. Conversely, the frequency of CD4^+^ and CD8^+^ T cells specific to NSP-2, NSP-14, and Nucleoprotein that express three key exhaustion markers (PD-1, TIGIT, or TIM-3) was significantly higher in LC patients than in RC controls. A cohort of the above LC patients (n=23; **Table S2**) and RC subjects (n=29) was also analyzed using antigen-specific tetramer staining and showed comparable results (**Fig. S2**) We also quantified canonical markers of T**_RM_**-like cells on SARS-CoV-2-specific CD4^+^ and CD8^+^ T cells and demonstrated significantly lower frequencies of CD69⁺, CXCR3⁺, CD103⁺, and IL-7R⁺ cells in LC patients compared with RC controls (**Fig. S2**). Because PBMCs are, by definition, circulating cells, these antigen-specific T cells were phenotyped as tissue-residency-marker-expressing (T_RM_-like) cells rather than as bona fide tissue-resident memory cells. This interpretation is consistent with previous reports documenting the presence of recirculating tissue-homing memory T cells in human peripheral blood ^29, 30, 31^. Taken together, these data support the hypothesis that low levels of functional antiviral T cells and the presence of significant levels of exhausted CD4^+^ and CD8^+^ T cells are central to, or a consequence of, the development of LC symptoms and may serve as an immunological signature for LC ^32, 33, 34^. Other reports have shown preferential expression of PD-1, TIGIT, and TIM-3 on SARS-CoV-2-specific CD8⁺ T cells in LC patients, implicating persistent viral antigen exposure in promoting the exhausted T cell phenotype ^1, 33, 35^. Together, these data suggest that antigen-specific CD4^+^ and CD8^+^ T cell dysfunction, rather than non-specific inflammation, could define LC cases, inform immunological phenotyping to guide antiviral or immunomodulatory therapies, and serve as a parameter to monitor for treatment responses ^33, 34^ ^36^.

**Figure 1.**
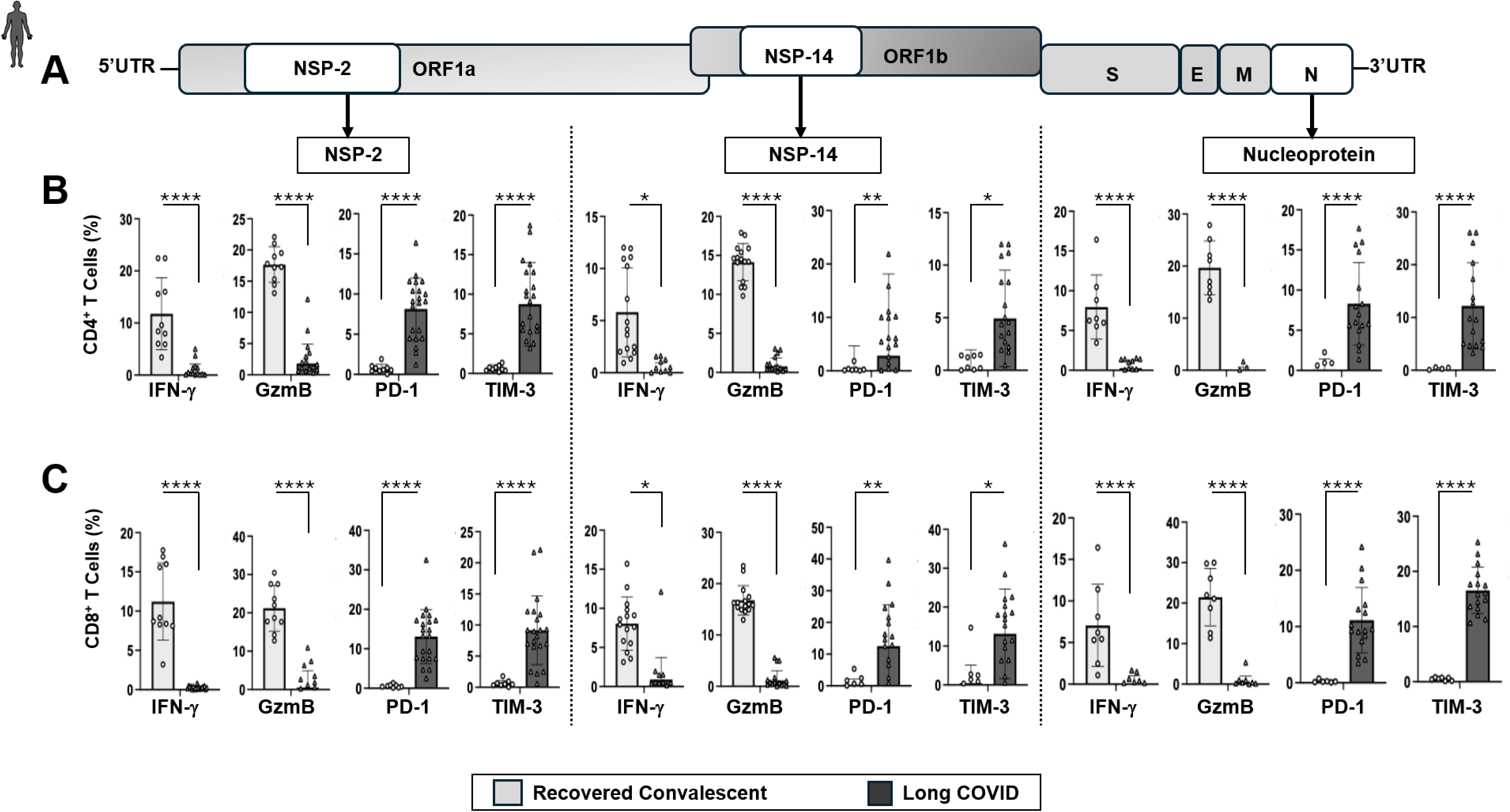
Frequency of functional and exhausted SARS-CoV-2-specific CD4^+^ and CD8^+^ T cells in LC patients vs. Recovered Convalescent (RC) individuals: (A) Schematic representation of the genomic organization of SARS-CoV-2, highlighting the three T cell antigens analyzed in this study: NSP-2, NSP-14, and Nucleoprotein (N). RC individuals (n = 33) and patients with a broad range of LC phenotypes (n = 56) were characterized based on symptoms as indicated in Table S1. To determine the frequency of functional and exhausted SARS-CoV-2 antigen-specific CD4+ and CD8+ T cells, PBMCs were collected and either left unstimulated or stimulated for 48 hours with a mixture of overlapping 15-mer peptide pools (1 µg/ml) from SARS-CoV-2 Nucleoprotein (LC n=16; RC n=8) and non-structural proteins NSP-2 (LC n=21; RC n=10) and NSP-14 (LC n=19; RC n=15), designed to capture both CD4⁺ and CD8⁺ T cell responses, or with phytohemagglutinin (PHA) as a positive control. Following stimulation, antigen-specific CD4^+^ and CD8^+^ T cells were subsequently analyzed by flow cytometry for the indicated markers of T cell function and exhaustion. (B) Shows average frequencies of GzmB- and IFN-γ-expressing CD4^+^ T cells specific to SARS-CoV-2 NSP-2, NSP-14, and Nucleoprotein antigens detected in 1 × 10⁶ PBMCs from LC patients vs. RC individuals. The average frequencies of PD-1- and TIM-3-expressing exhausted CD4^+^ T cells specific to each antigen detected in 1 × 10⁶ PBMCs from LC patients vs. RC individuals are also shown. (C) Shows average frequencies of GzmB- and IFN-γ-expressing CD8^+^ T cells specific to SARS-CoV-2 NSP-2, NSP-14, and Nucleoprotein antigens detected in 1 × 10⁶ PBMCs from LC patients vs. RC individuals. The average frequencies of PD-1- and TIM-3-expressing exhausted CD8+ T cells specific to each antigen, detected in 1 × 10⁶ PBMCs from LC patients vs. RC individuals, are also shown. The experiments were repeated 3 times. The bar graphs show the mean percentage (± SD) of functional T cells detected from LC patients and RC individuals. Differences in T cell frequencies between groups were determined and considered statistically significant at *P* < 0.05 ‘*’, *P* < 0.01 ‘**’, *P* < 0.0001 ‘****’.

### Mouse Model of Long COVID

The above human findings informed our subsequent T cell-targeted immunotherapy studies in a mouse model of LC. To develop this model, mice expressing hACE2, the SARS-CoV-2 receptor, were infected with increasing levels of SARS-CoV-2 Delta variant B.1.617.2 and we observed a dose-dependent effect on weight loss in the first eight days and increasing viral RNA levels in oropharyngeal swabs and fecal samples in the first 6 days (**Fig. S3**). On days 28-35 post-infection, we evaluated the performance of the animals in multiple tests for depressive-like behavior, sociability, short-term working memory, and physical endurance (**Fig. S6**). In each of these tests, we observed a dose-dependent deficit in performance with increasing levels of virus challenge **(Fig. 2).** We then harvested multiple organs at day 36 and observed viral RNA at levels relative to the infecting dose of virus (**Fig. 3**). We also evaluated the quantity and characteristics of T cells isolated from the lungs of animals on day 36 and found increasing levels of both CD4^+^ and CD8^+^ T cells expressing multiple exhaustion markers as a function of the infecting dose of virus targeting NSP-14 **(Fig. 4)**, NSP-2 **(Fig. S4)**, and Nucleoprotein **(Fig. S5)**. Based on our findings, we selected 2×10^4^ pfu as the optimal infecting dose to create a model consistent with many of the features of human LC.

**Figure 2.**
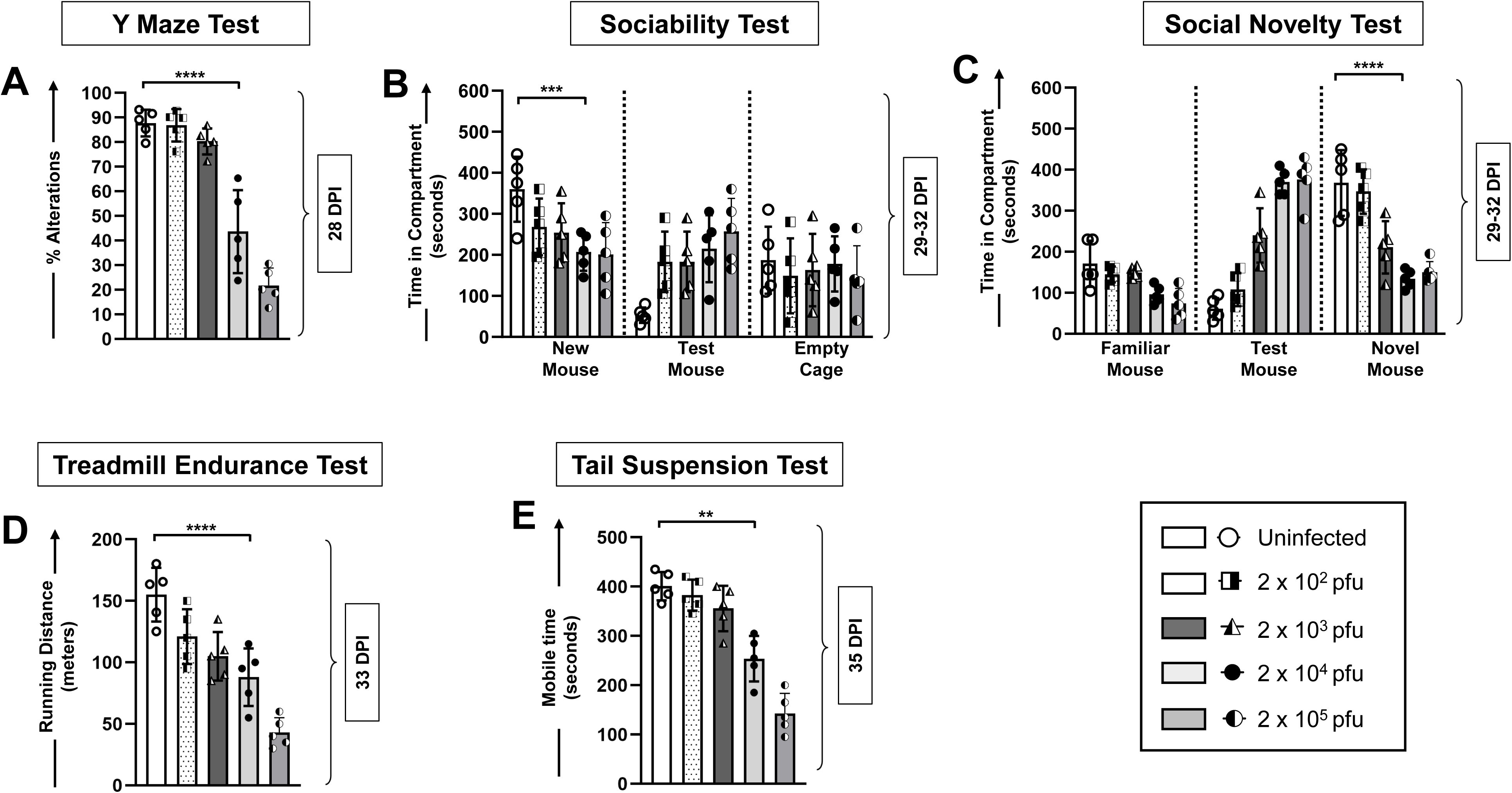
Long COVID symptomatology in hACE2 transgenic mice infected with the SARS-CoV-2 Delta variant: hACE2 transgenic mice were inoculated intranasally with 2 × 10^2^, 2 × 10^3^, 2 × 10^4^, or 2 × 10^5^ pfu of the SARS-CoV-2 Delta variant B.1.617.2 or left uninfected and were subjected to a panel of behavioral and cognitive tests between days 28 and 35 post-infection. (**A**) Y Maze Test, expressed as percent mobile spontaneous alternations, performed at 28 DPI. (**B**) Three-chamber Sociability Test, expressed as time spent (seconds) in the chambers containing the new mouse, the test mouse, or the empty cage, performed at 29-32 DPI. (**C**) Three-chamber Social Novelty Test, expressed as time spent (seconds) in the chambers containing the familiar mouse, the test mouse, or the novel mouse, performed at 29-32 DPI. (**D**) Treadmill Endurance Test, expressed as total running distance (meters), performed at 33 DPI. (**E**) Tail Suspension Test, expressed as total mobile time (seconds), performed at 35 DPI. Data are shown for individual mice; bars indicate the mean. Statistical significance was determined by the Mann-Whitney test. *P* < 0.01 ‘**’, *P* < 0.001 ‘***’, *P* < 0.0001 ‘****’; ns = not significant.

**Figure 3.**
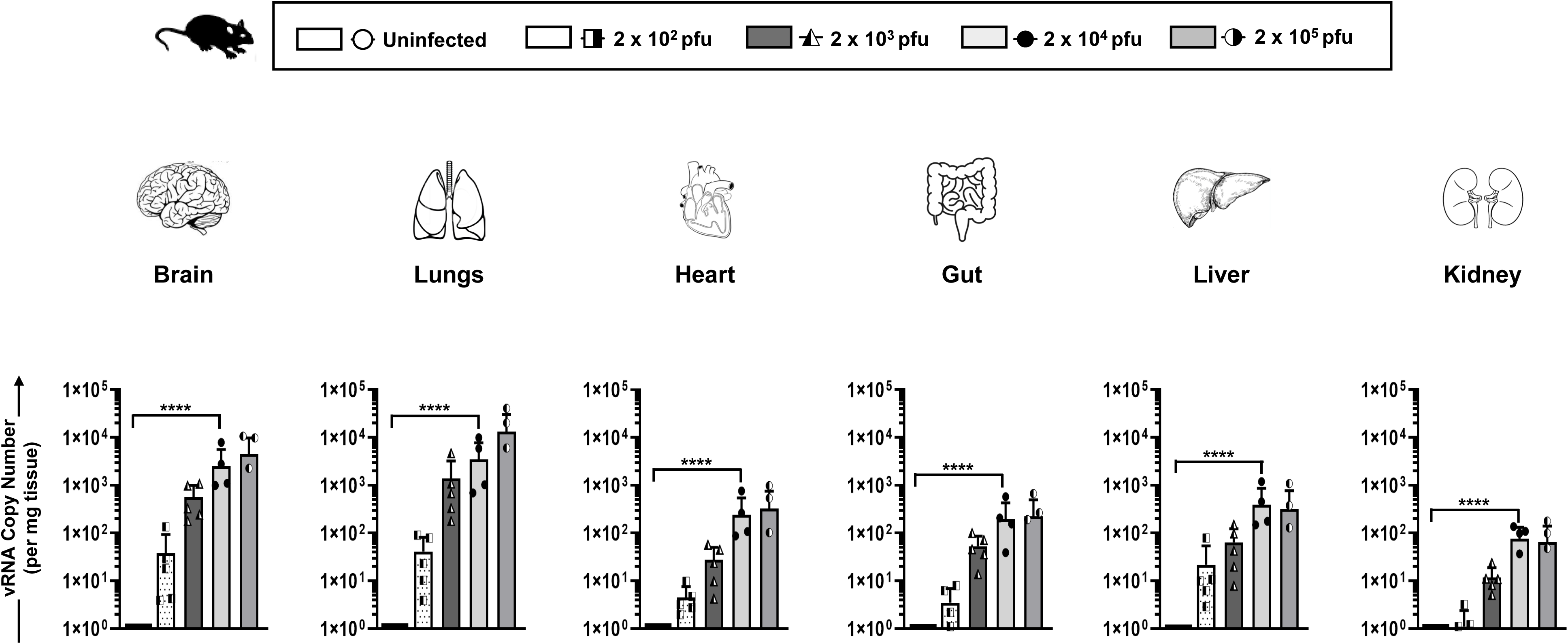
Viral reservoirs in tissues of hACE2 mice infected with the SARS-CoV-2 Delta variant: hACE2 transgenic mice were inoculated intranasally with 2 × 10^2^, 2 × 10^3^, 2 × 10^4^, or 2 × 10^5^ pfu of the SARS-CoV-2 Delta variant B.1.617.2 or left uninfected. On day 36 post-infection, brain, lungs, heart, gut, liver, and kidney tissues were collected, and viral RNA copy number per mg of tissue was quantified by RT-qPCR. Data are shown for individual mice; bars indicate the mean. Statistical significance was determined by the Mann-Whitney test. *P* < 0.0001 ‘****’.

**Figure 4.**
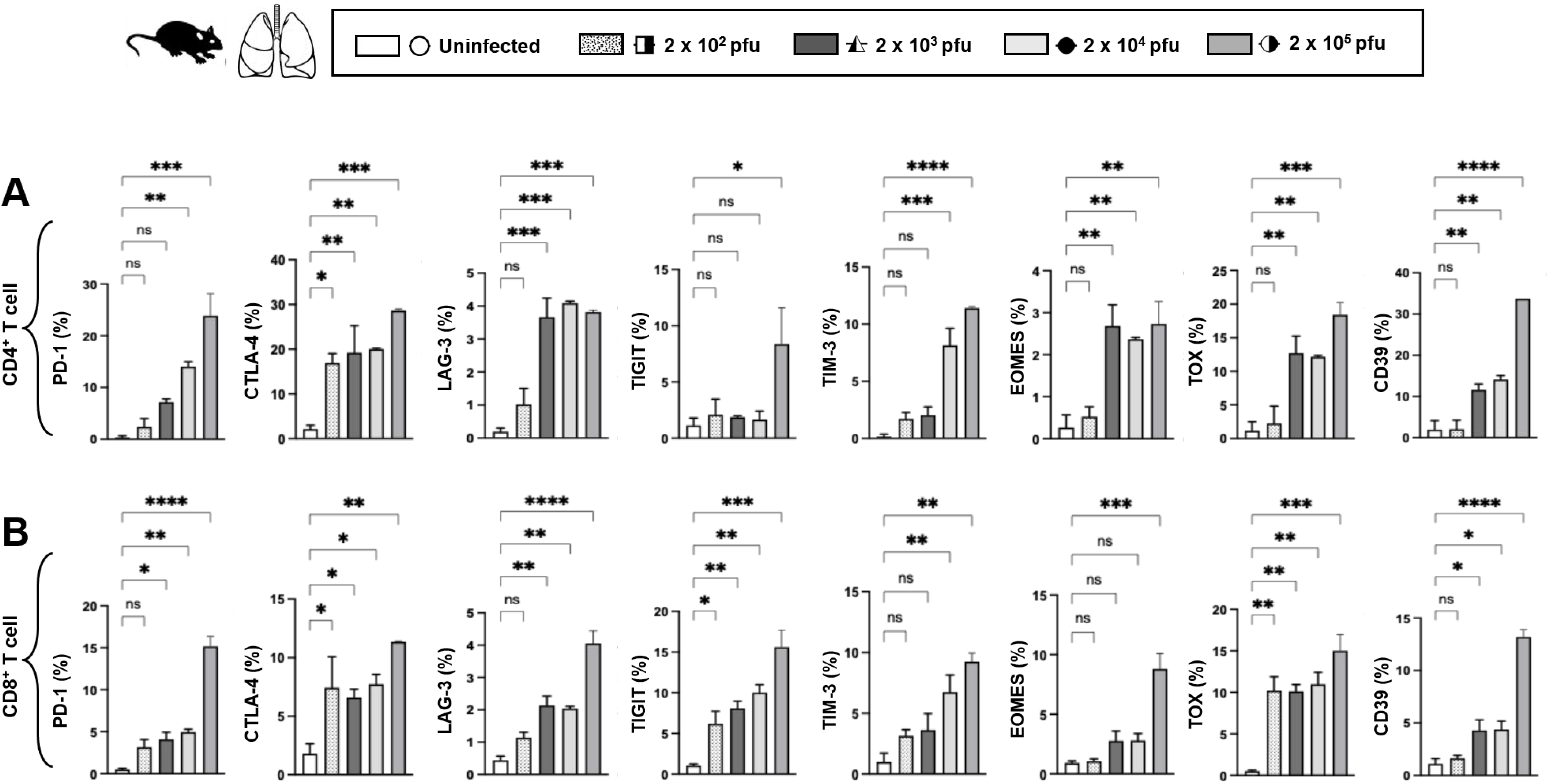
Exhaustion of NSP-14-specific T cells in the lungs of hACE2 mice infected with the SARS-CoV-2 Delta variant: hACE2 transgenic mice were inoculated intranasally with 2 × 10², 2 × 10³, 2 × 10⁴, or 2 × 10⁵ pfu of the SARS-CoV-2 Delta variant B.1.617.2 or left uninfected. Lungs were collected on day 36 post-infection, and single-cell suspensions were stimulated *in vitro* with overlapping 15-mer peptide pools from NSP-14. (**A**) Frequencies of CD4⁺ T cells expressing the exhaustion and immune-checkpoint markers PD-1, CTLA-4, LAG-3, TIGIT, TIM-3, and CD39, and the exhaustion-associated transcription factors EOMES and TOX. (**B**) Frequencies of CD8⁺ T cells expressing the same markers. Data are represented as mean ± SEM from 5 mice per group. Statistical significance was determined by unpaired two-tailed Student’s t-test (*P* < 0.05 ‘*’, *P* < 0.01 ‘**’, *P* < 0.001 ‘***’, *P* < 0.0001 ‘****’, ns = not significant).

### Immunotherapy improves antiviral T cell function

Lungs from treated and untreated mice were collected 54 days post-infection; lung cell suspensions were prepared and stimulated with pools of 15-mer overlapping peptides from NSP-2, NSP-14, or Nucleoprotein (**Fig. S8**). The frequency and phenotype of lung-derived antigen-specific CD8^+^ and CD4^+^ T cells were compared in treated versus untreated mice (**Fig. 5**). On day 54 post-infection, mice treated with the immunotherapy exhibited frequent functional antigen-specific CD4^+^ and CD8^+^ T cells expressing CD69, IFN-γ, or GzmB (**Fig. 5A**). In contrast, untreated mice exhibited more frequent exhausted antigen-specific CD4^+^ and CD8^+^ T cells expressing PD-1, CTL-4, LAG-3, TIGIT, TIM-3, EOMES, TOX and CD-39 than treated mice (**Fig. 5B**). Altogether, these results demonstrate that the immunotherapy elicited airway-resident antigen-specific GzmB^+^ CD4^+^ and GzmB^+^ CD8^+^ cytotoxic T cell (T_CYT_ cells), and CD69^+^ or IFN-γ^+^ CD4^+^ and CD8^+^ effector T cells (T_EFF_ cells).

**Figure 5.**
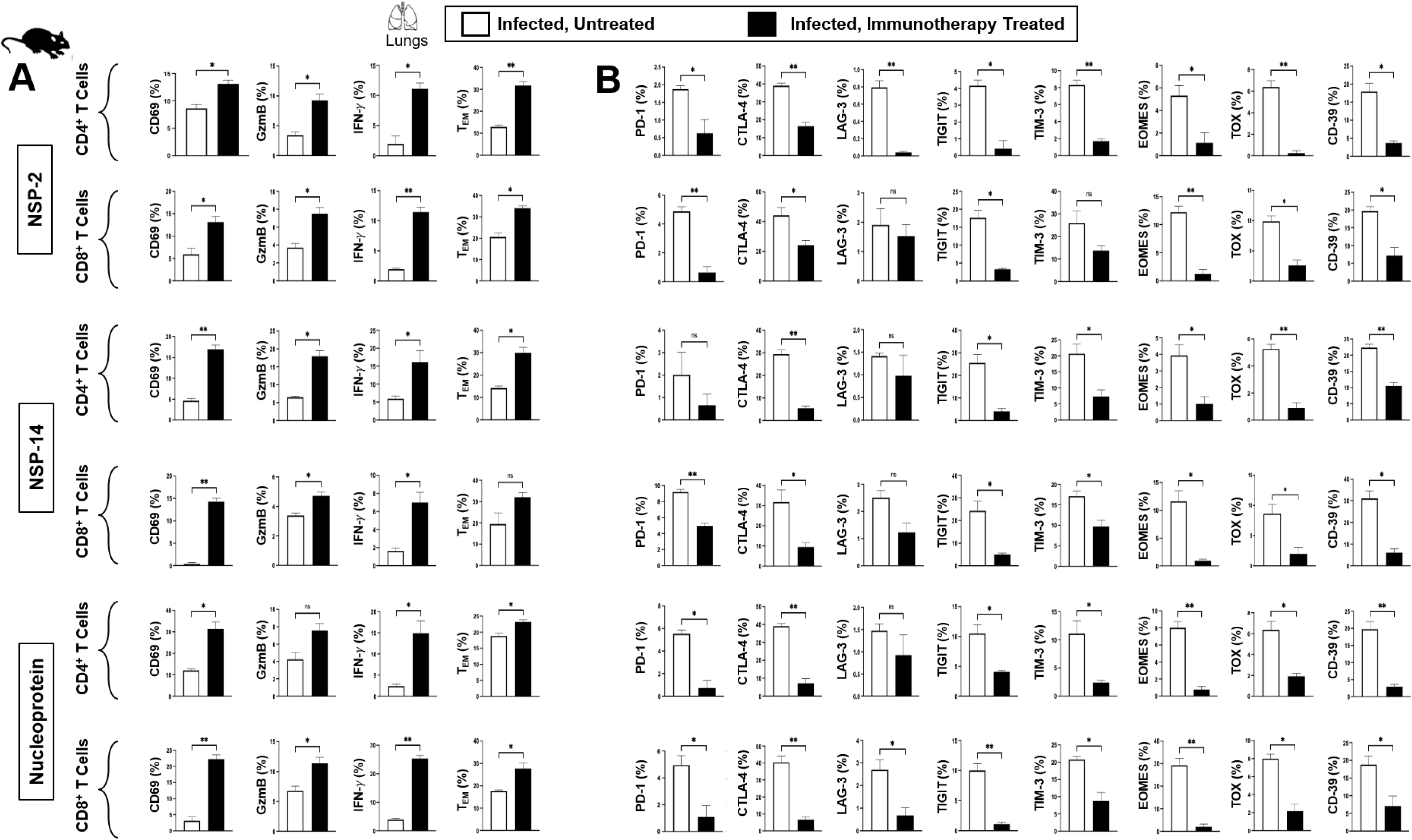
Immunotherapy reverses lung-resident T cell dysfunction : hACE2 transgenic mice were infected by intranasal inoculation with 2 x 10⁴ pfu of SARS-CoV-2 Delta variant B.1.617.2 and were treated with immunotherapy comprised of three individual mRNAs expressing NSP-2, NSP-14 or Nucleoprotein derived from Omicron BA.2 strain formulated as LNPs (1µg total dose of mRNA) either 28 days or 49 days post-infection (DPI) or left untreated. Lungs from treated and untreated mice were collected on 28 and 54 days post-infection, respectively; lung cell suspensions were prepared and stimulated with pools of 15-mer overlapping peptides from NSP-2, NSP-14, or Nucleoprotein. The frequency and phenotype of lung-derived NSP-2-, NSP-14-, and Nucleoprotein-specific CD8^+^ and CD4^+^ T cells were compared in treated versus untreated mice Flow cytometric quantification of lung-isolated CD4^+^ and CD8^+^ T cells from mice was done as described above. Data shown are for the mice treated on day 28 pi and tissue samples collected on day 54 pi. (**A**) Frequencies of functional effector and memory phenotypes, including early activation (CD69), cytotoxicity (GzmB), inflammatory cytokine production (IFN-γ), and effector memory T cell differentiation (T_EM_; CD44^+^CD62L^-^). (**B**) Expression profiles of dysfunction markers, including immune checkpoint receptors (PD-1, CTLA-4, LAG-3, TIGIT, TIM-3, CD39) and exhaustion-associated transcription factors (EOMES, TOX). Data are represented as mean ± SEM. Statistical significance was determined by unpaired two-tailed Student’s t-test (*P* < 0.05 ‘*’, *P* < 0.01 ‘**’, ns = not significant).

### Immunotherapy reduces viral reservoirs

We next investigated whether boosting effector functions of the antigen-specific CD4⁺ and CD8⁺ T_RM_ cells with immunotherapy would be associated with an effect on viral reservoirs. The immunotherapy significantly reduced viral reservoirs across multiple organs in the treated versus untreated groups of mice (**Figs. 6A** to **6E**). The most dramatic reductions in viral reservoirs in the immunotherapy-treated group were observed in the gut, brain, and lungs (*P* < 0.05, assessed using the Mann-Whitney test). Treatment with 1 µg HSV gD mRNA/LNP had no impact on the levels of tissue virus, demonstrating the antigen specificity of this effect for NSP-2, NSP-14, and Nucleoprotein. This suggests that the immunotherapy acts through a targeted, virus-directed mechanism rather than a general immunostimulatory effect. Overall, these findings demonstrated that the boosting of CD4⁺ and CD8⁺ T cells induced by immunotherapy led to the significant reduction of viral reservoirs and/or viral RNA (vRNA) across multiple organs in the mice.

**Figure 6.**
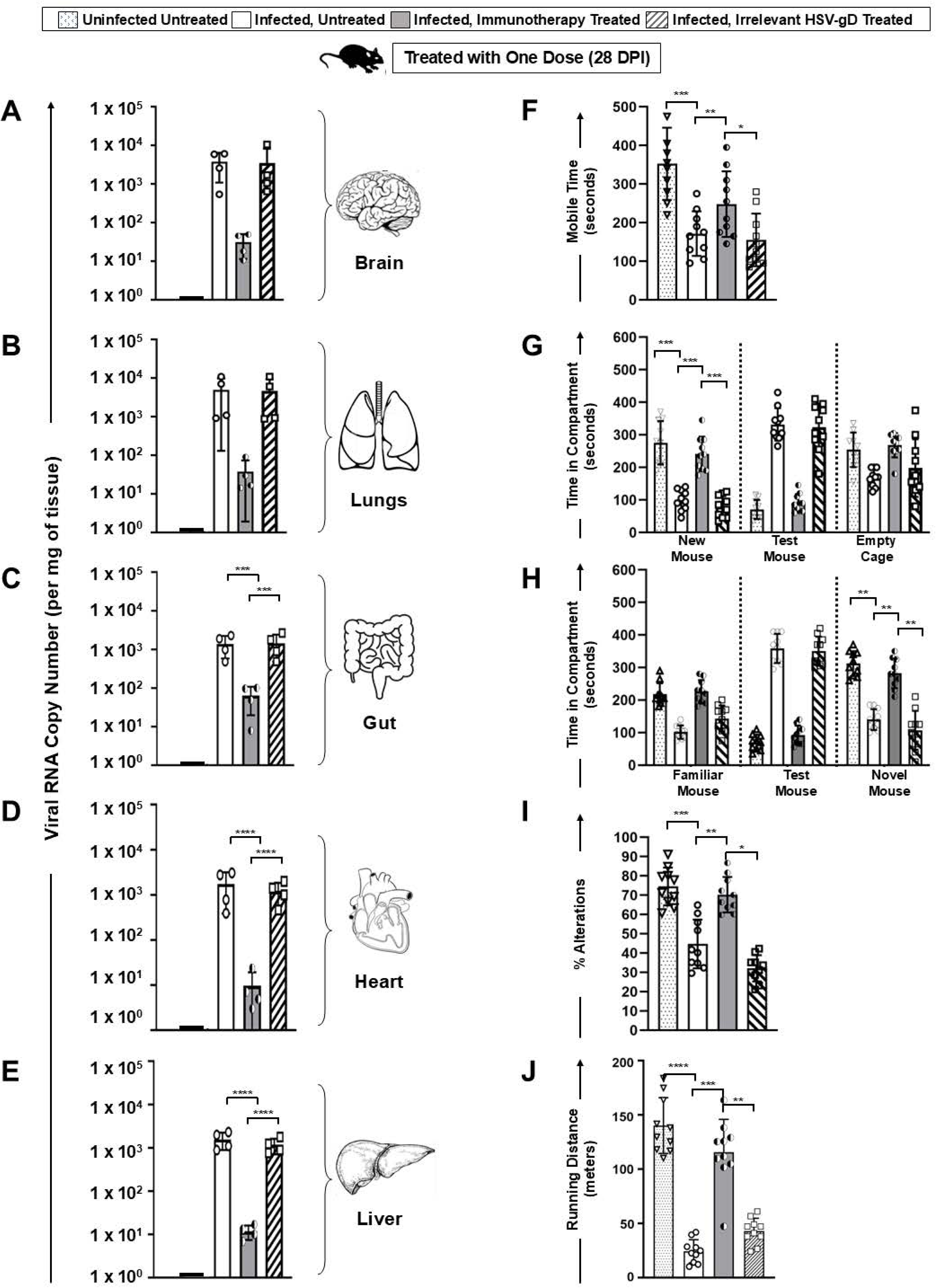
A single dose of immunotherapy reduces viral reservoirs and alleviates Long COVID symptoms: hACE2 transgenic mice were infected intranasally with the SARS-CoV-2 Delta variant B.1.617.2 (2 × 10^4^ pfu) on day 0. On day 28 post-infection, mice received a single 1 µg dose of the mRNA/LNP-based T cell immunotherapy expressing NSP-2, NSP-14, and Nucleoprotein, a single dose of an irrelevant HSV-gD mRNA/LNP control immunotherapy, or no treatment; uninfected, untreated mice served as controls. Behavioral and cognitive tests were performed between days 42 and 54 post-infection: (**A**) Mobile time (seconds) in the Tail Suspension Test. (**B**) Time spent (seconds) in each chamber in the three-chamber Sociability Test. (**C**) Time spent (seconds) in each chamber in the three-chamber Social Novelty Test. (**D**) Percent spontaneous alternation in the Y Maze Test. (**E**) Total running distance (meters) in the Treadmill Endurance Test. Viral RNA copy number per mg of tissue was determined in (**F**) Brain, (**G**) Lungs, (**H**) Gut, (**I**) Heart, and (**J**) Liver of mice on day 54 post-infection. Data are shown for individual mice; bars indicate the mean. Statistical significance was determined by the Mann-Whitney test. *P* < 0.05 ‘*’, *P* < 0.01 ‘**’, *P* < 0.001 ‘***’, *P* < 0.0001 ‘****’; ns = not significant.

A growing scientific consensus holds that, in a substantial proportion of LC patients, symptoms may be driven by virus reservoirs and/or vRNA that persist for months to years across multiple organs ^1, 37, 38^ ^23^. Consistent with human autopsy data demonstrating the presence of vRNA across diverse anatomical sites, including the lungs, liver, heart, kidneys, gut, salivary glands, eyes, and brain, up to 230 days post-acute infection^37^, we similarly detected persistent viral reservoirs at 125 days post-infection in the lungs, liver, heart, kidneys, gut, eyes, and brain of the hACE2 mice infected with SARS-CoV-2 Delta strain. (data not shown)

### Immunotherapy improves LC symptoms

To evaluate the therapeutic efficacy of the immunotherapy against neuropsychiatric sequelae of LC, we employed a panel of standardized memory, cognitive, and behavioral tests on day 59 post-infection in treated and age-matched untreated control cohorts (*n* = 10 per group) (**Figs. S6** and **S7**). The Tail Suspension Test (TST) was used to quantify behavioral despair, a neuropsychiatric manifestation in LC patients (**Fig. S6A**). As shown in **Fig. 6F**, untreated LC mice exhibited predominantly immobile, depression-like postures consistent with chronic neuroimmune pathology previously described in LC and other virus-driven neuroinflammatory syndromes ^35, 39^. In contrast, immunotherapy-treated LC mice exhibited significantly greater escape-oriented mobility (**Fig. 6F**). HSV gD mRNA/LNP showed no benefit, demonstrating the antigen-specific effect of the immunotherapy. These results indicate that immunotherapy, shown to boost effector functions of the antigen-specific CD4⁺ and CD8⁺ T cells, is sufficient to reverse depression-like behavioral despair in LC ^32, 40^.

To assess social withdrawal, as commonly seen in LC patients ^1^ ^4^ ^2^ ^3^, we employed the Three-Chamber Sociability Test, which quantifies the preference for a social partner over an inanimate object ^41^. During the sociability phase, a stimulus mouse was introduced into one lateral chamber while the opposite chamber contained an empty cage (**Fig. S6B**). On day 59 post-infection, untreated LC mice remained mostly in the central chamber, consistent with immune-mediated disruption of prosocial motivation (**Fig. 6G**). In contrast, immunotherapy-treated LC mice showed robust positive social behavior, preferentially exploring the new mouse (**Fig. 6G**). HSV gD mRNA/LNP showed no benefit, demonstrating the antigen-specific effect of the immunotherapy. These findings suggest that immunotherapy-enhanced effector functions of antigen-specific CD4⁺ and CD8⁺ T cells likely reversed the suppression of social motivation.

To probe social memory and recognition, cognitive functions dependent on intact hippocampal and prefrontal immune-neural circuitry, we used the Three-Chamber Social Novelty Test ^42^. In this model, the test mouse can choose between a familiar and a novel mouse. Preference for the novel mouse indicates social memory, novelty-seeking, and motivational salience (**Fig. S6C**). On day 59 post-infection, untreated LC mice remained mainly in the center chamber, reflecting deficits in social novelty discrimination consistent with hippocampal neuroinflammation and T cell infiltration reported in post-COVID neuropathology (**Fig. 6H**). In contrast, immunotherapy-treated LC mice preferentially explored the novel mouse, demonstrating preserved social recognition and memory in the initial mouse. HSV gD mRNA/LNP showed no benefit, demonstrating the antigen-specific effect of the immunotherapy. These results suggest that immunotherapy reverses neuroimmune-mediated deficits in social cognition and memory.

We next evaluated hippocampal-dependent spatial working memory as assessed by spontaneous alternation behavior using the Y Maze Test (**Fig. S6D**). Untreated LC mice exhibited significantly reduced alternation percentages on day 59, indicating impaired short-term spatial memory and cognitive flexibility (**Fig. 6I**). In contrast, immunotherapy-treated mice demonstrated high alternation rates, consistent with immunotherapy-mediated reduction of neuroinflammatory burden and restoration of hippocampal function. HSV gD mRNA/LNP showed no benefit, demonstrating the antigen-specific effect of the immunotherapy.

Chronic fatigue was assessed using a Treadmill Endurance Test in which distance traveled over 30 minutes served as a proxy for sustained physical effort (**Fig. S6E**). On day 42 post-infection, untreated SARS-CoV-2-infected mice ran markedly shorter distances (∼25 m) than uninfected controls (∼140 m), reflecting an abnormal, short-lived effort phenotype consistent with post-viral chronic fatigue seen in LC patients ^22^ (**Fig. 6J**). A single 1µg dose of immunotherapy administered on day 28 largely restored running capacity to ∼115 m, 14 days after treatment, approaching levels detected in control non-infected mice. This reflects a reversal of chronic fatigue to a more normal, sustained effort, whereas mice treated with an irrelevant HSV gD-based immunotherapy showed no improvement (∼40 m), demonstrating the antigen-specific effect of the immunotherapy. This pattern was durable, persisting through day 63 post-infection (35 days after treatment), with mice treated on day 28 sustaining ∼125 m compared to ∼30 m in untreated and ∼48 m in HSV gD-treated mice (data not shown). Comparable results were seen in mice treated on day 49 and evaluated on day 70 (data not shown). Differences between groups were statistically significant (*P* < 0.0001 to *P* < 0.01) at both time points, indicating that the therapeutic effect of immunotherapy on endurance was both robust and long-lasting after a single administration.

### Immunotherapy in mice infected with Delta or Omicron variants

As with the Delta variant, untreated Omicron KP.3-infected mice showed persistent virus reservoirs in all tissues evaluated, high levels of exhausted T cells, and LC-like behavioral and cognitive deficits. Treatment with immunotherapy on day 28 significantly reduced persistent vRNA copy numbers at 54 DPI in the tissues of both Delta- and Omicron-infected mice, by roughly 1-2 logs (*P* < 0.0001; **Figs. 6F** to **6J**). Assays of tissue-resident T cells from the lungs showed low levels of functional T cells and high levels of exhausted T cells in untreated mice (**Fig. S8**). Conversely, animals treated with immunotherapy showed higher levels of functional T cells and lower levels of exhausted T cells against all three target proteins (**Fig. S8**). As with the Delta variant, immunotherapy-treated Omicron-infected mice performed significantly better than untreated infected mice in all four cognitive and behavioral tests (*P* < 0.01 to *P* < 0.0001), with values approaching those of uninfected mice **(Figs. 6F** to **6J** and **Fig. S9).** Together, these results show that T cell-targeted immunotherapy expressing the conserved NSP-2, NSP-14, and Nucleoprotein antigens reduces multi-organ viral reservoirs and alleviates LC-like symptoms in animals infected with either variant.

## DISCUSSION

In the aftermath of the first waves of the COVID-19 pandemic, a substantial subset of SARS-CoV-2 survivors began presenting with prolonged or newly emerging health complications extending well beyond the acute phase of infection - a phenomenon now recognized clinically as LC or Post-Acute Sequelae of SARS-CoV-2 (PASC) ^3, 43, 44^.

The current scientific consensus suggests that in a large proportion of LC patients, the symptoms are driven by reservoirs of virus and/or viral RNA (vRNA) that persist for months to years after acute infection, across multiple organs, notably the gut and nervous system^9, 10, 11^. Intermittent or continuous replication of persistent virus and vRNA can produce viral proteins that drive chronic inflammation and provide sustained antigenic exposure, thereby triggering the exhaustion of antiviral CD4^+^ and CD8^+^ T cells and leading to LC symptoms ^7, 11, 45^. Autopsies of deceased patients showed persistent SARS-CoV-2 RNA in multiple anatomic sites, including olfactory bulbs, tonsils, lungs, liver, heart, kidney, gut, salivary glands, eyes (retinal neuronal cells and corneal epithelium), and brain as late as 230 days post-acute infection ^37^. As observed in humans, we detected viral reservoirs and exhausted antiviral T cell responses up to 125 days post-infection in multiple organs in our mouse model of LC.

We demonstrated that Recovered Convalescent controls (i.e., those individuals who cleared acute infection and never developed any LC symptoms) exhibited high frequencies of functional IFN-γ-producing and GzmB^+^ CD4^+^ and CD8^+^ T cells expressing high levels of tissue-homing and tissue-residency receptors (i.e., CXCR3, CD69, CXCR6, CD49a, CD103, and IL-7R) specific for three highly conserved SARS-CoV-2 antigens, NSP-2, NSP-14, and Nucleoprotein that we had previously identified as targets for protective T cell-mediated immunity ^5, 14, 46^. In contrast, patients with LC had high frequencies of dysfunctional/exhausted PD-1^+^, TIM-3^+^, TIGIT^+^, CD4^+^ and CD8^+^ T cells. These data extend previous reports and are consistent with the hypothesis that dysfunctional T cells pose a problem in LC ^33^. Furthermore, the presence of exhausted antiviral T cell responses could form the basis of a diagnostic biomarker to identify *bona fide* LC patients and serve as an outcome measure to demonstrate the effectiveness of an immunotherapeutic intervention in clinical trials.

We generated and characterized a LC mouse model with: (1) susceptibility to human isolates of SARS-CoV-2 ^18, 21^; (2); induction of antiviral CD4^+^ and CD8^+^ T cell responses; (3) measurement of virus reservoirs across multiple organs; and (4) neuro-inflammation and neuropathology linked to decreases in recognition memory, depression, sociably as well as physical endurance characterized using established tests. Our results showed that a single administration of immunotherapy targeting NSP-2, NSP-14, and Nucleoprotein enhanced functional antiviral T cell responses, reduced the levels of T cells expressing exhaustion markers, and facilitated clearance of viral reservoirs (**Fig. S10**). Importantly, treatment of LC mice ameliorated a variety of cognitive, behavioral, and physical deficits commonly seen in human LC patients ^47^ (**Fig. S10**). The Tail Suspension, Sociability, Social Novelty, and Y Maze tests demonstrated a marked reduction in memory, depression and sociability impairments with immunotherapy, while the Treadmill Endurance test showed that immunotherapy rapidly resulted in a nearly complete reversal of the physical deficit.

Beyond the current scientific consensus that virus and viral RNA (vRNA) that persist in tissues and are considered a driver of downstream immune, metabolic, and neurological pathologies, reactivation of latent pathogens such as Epstein-Barr Virus (EBV) due to COVID-induced immune downregulation, including impaired interferon signaling, has been identified as another potential factor in LC. Additional contributing mechanisms of LC include autoimmunity, microvascular and endothelial injury, dysbiosis, and abnormal tissue remodeling, suggesting that LC represents may evolve to a spectrum of overlapping pathobiological processes rather than discrete disease entities following the virus persistence. While biopsy-based detection often underestimates prevalence due to sampling limitations, emerging reports suggest that 60-80% of LC patients likely harbor viral reservoirs, though only 30-40% may show active immune signaling *via* antigen-specific T cells or plasmablasts. The variation in reported percentages stems from differences in study design and detection methods, such as single-molecule array testing, T cell activation studies, and MENSA assays. However, achieving high feasibility for the success of T cell-targeted immunotherapy to prevent LC during acute infection or ameliorate existing LC symptoms may require targeting patients with detectable viral biomarkers and viral vRNA persistence, such as platelet-associated RNA or circulating antigen (e.g., Spike protein or N).

SARS-CoV-2-specific exhausted T cells are emerging as a promising immunological biomarker for identifying and stratifying people with LC ^48^. Consistent with our findings, several studies have reported that SARS-CoV-2-specific CD8⁺ T cells from LC patients preferentially express inhibitory receptors such as PD-1, TIGIT, and TIM-3 compared with recovered convalescent controls, consistent with an exhaustion phenotype linked to ongoing antigenic stimulation ^33^ ^49^. These exhausted SARS-CoV-2-specific T cells are enriched among virus-specific tetramer⁺ cells, whereas global CD8⁺ T cells appear less altered, suggesting they are due to persistent viral or antigen exposure rather than a non-specific post-infectious change in immune function. LC cohorts also show persistent signatures of T cell dysregulation and immune exhaustion, with reduced activation markers and increased exhaustion-associated transcriptional programs months after infection ^33^. Markers of T cell activation/exhaustion measured in plasma (for example, sTIM-3, sCD25, sLAG-3) correlate with persistent post-COVID-19 conditions in home-isolated patients, indicating that T cell exhaustion biology tracks with symptom burden and could be exploited as a minimally invasive biomarker axis. Longitudinal studies over 24 months demonstrated that SARS-CoV-2-specific T cells in LC maintain distinct phenotypic and TCR signatures over time, suggesting that antigen-specific exhausted T-cell profiles could help distinguish chronic disease from full recovery^50^. Using exhausted SARS-CoV-2-specific T cells as a biomarker is attractive because it directly reflects an antigen-driven T-cell dysfunction-rather than nonspecific inflammation. Such a biomarker could (1) improve case definition by distinguishing LC patients from recovered convalescent controls or from other fatigue/inflammatory syndromes when standard tests are normal ^48^; (2) enable immunological characterization (for example, high-exhaustion vs predominantly inflammatory phenotypes), which is critical for matching patients to antiviral or immunomodulatory therapies and for inclusion criteria in clinical trials ^33^; (3) provide a quantitative readout to monitor treatment response, where successful clearance or control of SARS-CoV-2 reservoirs would be expected to reduce exhaustion ^50^.

Despite the large and growing burden of disease and over 100 clinical trials conducted in the U.S., no treatments for LC have been approved. Human clinical trials conducted so far have been largely observational or designed to treat symptoms, with a few interventional clinical trials using repurposed antiviral and immunomodulatory drugs, including monoclonal antibodies and extended Paxlovid treatment, which have so far been ineffective ^51, 52^. T cell-targeted immunotherapy offers a novel antiviral strategy to address the dysfunctional T cell responses observed in LC patients as means to address a potential root cause of disease.

Several limitations of the current studies merit consideration. The cohorts of LC patients were relatively small, with demographic imbalances and symptom clusters skewed toward behavioral and cognitive manifestations. Future studies should include a broader cohort of patients better reflecting the diversity of LC symptoms. Flow cytometry-based immunophenotyping, while informative, limits mechanistic resolution; future work should incorporate single-cell transcriptomics and CyToF for deeper characterization of exhausted T cell subsets and antigen-specific immune dynamics. In addition, the 48-hour in vitro peptide stimulation used for the human T cell analyses may influence T cell activation, viability, and surface-marker expression, and dual (two-color) tetramer labeling was not performed in the present study. Although tetramer-negative controls and fluorescence-minus-one-based gating were used to limit nonspecific events, dual tetramer labeling would further strengthen the identification of low-frequency antigen-specific T cells, and we plan to incorporate it in future studies. Constraints in the mouse model include the absence of prior vaccination or infection experience, the lack of co-infections such as EBV, and species-specific differences in innate immune regulation, all of which diverge from the immunological complexity of human LC. Distinguishing residual viral RNA from replication-competent virus over time remains a technical challenge. Future studies will incorporate longitudinal monitoring, later time points, infection with additional SARS-CoV-2 variants, and the definition of the molecular bases for (1) T cell exhaustion following acute infection, (2) T cell activation in symptomatic LC mice, and (3) the relationship between virus reservoirs and LC symptoms. These data will provide a rational path to de-risk the clinical translation of T cell-targeted immunotherapy and to link mechanistic readouts (e.g., interferon pathway activation, antigen-specific T-cell dynamics, cytokine/chemokine profiles, inflammatory markers, behavioral outcomes) to therapeutic efficacy in LC patients.

Nonetheless, our human and preclinical data in the LC mouse model validate NSP-2, NSP-14, and N as important immunological targets for immunotherapy and support the proposed hypothesis that multi-organ viral reservoir persistence drives CD4⁺ and CD8⁺ T cell exhaustion, perpetuating LC symptomatology, as illustrated in **Fig. S10**. Our findings position immunotherapy, targeting conserved SARS-CoV-2 antigens, as a promising strategy to restore T cell effector function, promote viral reservoir clearance across multiple organs, and reverse the multidimensional memory, behavioral, cognitive, sociability, and physical endurance deficits. These results provide a compelling mechanistic rationale for rigorous evaluation of immunotherapy in human clinical trials.

## MATERIALS & METHODS

### Human study population cohort

Convalescent individuals who recovered from acute COVID-19 infection (Recovered Convalescent) and patients with Long COVID (LC) were enrolled at the University of California Irvine Medical Center (January 2023-February 2026) under an approved IRB protocol (#2020-5779). Written informed consent was obtained from all participants. SARS-CoV-2 positivity was defined by a positive RT-PCR test on a respiratory tract sample. Demographic characteristics of the two cohorts are summarized in **Tables S1 and S2**.

### Human Peripheral Blood Mononuclear Cells and T cell Assays

PBMCs were isolated from the peripheral blood of Long COVID (LC) patients and Recovered Convalescent (RC) individuals. To determine the frequency of functional and exhausted SARS-CoV-2 antigen-specific CD4^+^ and CD8^+^ T cells, PBMCs were stimulated for 48 hours with overlapping peptide pools (1 µg/ml) from the SARS-CoV-2 non-structural proteins NSP-2 and NSP-14 and Nucleoprotein designed to stimulate both CD4⁺ and CD8⁺ T cell responses, in RPMI-1640 supplemented with 10% FBS, sodium pyruvate, L-glutamine, non-essential amino acids, and antibiotics. Protein transport was inhibited with BD GolgiStop (10 µg/mL) and GolgiPlug (1 µg/mL) for the final 4-6 hours at 37°C. Flow Cytometry data are shown as the average frequencies of IFN-γ, GzmB, PD-1, TIGIT, or TIM-3-expressing CD4^+^ and CD8^+^ T cells specific to SARS-CoV-2 NSP-2, NSP-14, and Nucleoprotein antigens detected in 1 × 10^6^ PBMCs from Recovered Convalescent vs. LC patients. For intracellular staining, cells were fixed with 4% PFA, permeabilized with the Cytofix/Cytoperm kit (BD Biosciences), and stained for Granzyme B and IFN-γ. Approximately 100,000 lymphocyte-gated events were acquired on a BD LSRFortessa X-20 and analyzed with FlowJo v10. The gating strategy followed our previously published methods, gating on lymphocytes, singlets, live cells (Zombie Aqua), and then CD4⁺ and CD8⁺ T cells. Statistical analyses were performed using GraphPad Prism (version 10; GraphPad Software, La Jolla, CA).

### Peptide epitopes

15-mer peptides, overlapping by 10 amino acids, covering NSP-2 (251 aa - 330 aa; pool 2 comprising of 14 peptides overlapping by 10aa), NSP-14 (5,923 aa – 5,997aa; pool 1 comprising of 13 peptides overlapping by 10aa), and Nucleoprotein (301aa - 360aa; pool 7 comprising of 10 peptides overlapping by 10aa) were synthesized by 21st Century Biochemicals Inc. (Marlborough, MA) and confirmed to be >95% pure by reverse-phase HPLC and mass spectrometry.

### Viruses

SARS-CoV-2 Delta (B.1.617.2) variant (isolate h-CoV-19/USA/MA29189; Batch number: G87167) was obtained from Microbiologics (St. Cloud, MN). The SARS-CoV-2 Omicron (KP.3) variant was obtained from the Biodefense and Emerging Infections Research Resources Repository (BEI Resources, USA) (isolate NR-59892).

### mRNA synthesis and LNP formulation

NSP-2 (nucleotide range: 469 bp - 1867 bp), NSP-14 (nucleotide range: 13168 bp - 13177 bp), and Nucleoprotein (nucleotide range: 28206 bp - 29454 bp) sequences were derived from SARS-CoV-2 Omicron BA.2 (GenBank OM617939) and synthesized by *in vitro* transcription using T7 RNA polymerase (MegaScript; Thermo Fisher Scientific, Waltham, MA) on linearized codon-optimized plasmid templates with complete pseudouridine substitution by TriLink Biotechnologies using proprietary CleanCap® technology. The synthesized polyadenylated (∼80As) mRNAs were subjected to DNase and phosphatase treatment, followed by Silica membrane purification. Finally, the synthesized mRNAs were each prepared as a 1.00 ± 6% mg/mL solution in 1 mM Sodium Citrate, pH 6.4. Purified mRNAs were analyzed by agarose gel electrophoresis and were kept frozen at −20°C.

### LNP formulation

The mRNAs were formulated into LNPs using an ethanolic lipid mixture of an ionizable cationic lipid and an aqueous buffer system. A customized GenVoy-ILM-based lipid nanoparticle (Identifier IL00V41) containing an ionizable cationic lipid and with compositions of phospholipid, cholesterol, and stabilizer in an aqueous buffer system was provided by Precision NanoSystems (PNI) (now Cytiva) (Vancouver, BC, Canada) ^53^. The physical properties associated with this LNP are Particle Size (94 nm), PDI (0.154), Encapsulation Efficiency (98.4%), and Zeta Potential (-3). Formulated mRNA/LNPs were stored at -80°C ^53^. An irrelevant control mRNA/LNP encoding herpes simplex virus glycoprotein D (HSV-gD) was prepared by the same procedure as an antigen-specificity control.

### Virus dose-dependence study of Long COVID development in hACE2 transgenic mice

hACE2 transgenic mice were intranasally infected under ABSL-2 containment with 2 × 10^2^, 2 × 10^3^, 2 × 10^4^, or 2 × 10^5^ pfu of the SARS-CoV-2 Delta variant B.1.617.2 (n = 5 mice per group) or were left uninfected as controls. Body weight was monitored on days 1-14, 21, 28, and 35 post-infection. Oropharyngeal swabs and fecal samples were collected on days 3, 6, 9, 15, 21, 28, and 35 post-infection for viral RNA quantification. Behavioral and cognitive tests (Y Maze Test, three-chamber Sociability Test, three-chamber Social Novelty Test, Treadmill Endurance Test, and Tail Suspension Test) were performed between days 28 and 35 post-infection. On day 36 post-infection, mice were euthanized, lungs were harvested for T cell analysis, and brain, lungs, heart, gut, liver, and kidney tissues were collected for viral RNA quantification.

### hACE2 mice infection with SARS-CoV-2 Delta variant and T cell-targeted immunotherapy

hACE2 transgenic mice were intranasally infected with SARS-CoV-2 Delta (2 × 10^4^ PFU) under ABSL-2 containment. mRNA/LNP immunotherapy or saline control (100 µL) was administered intramuscularly at the indicated time points. Tissue samples were collected at the indicated time points to assess T cell responses and viral burden. All animal experiments were approved by the University of California Irvine IACUC (Protocol AUP-22-086) and conducted in accordance with NIH guidelines for laboratory animal care. Sample sizes (n = 10 per group) were determined by power analysis (>80% power); animals were randomly assigned to groups, and the study was performed in a double-blind manner. A priori exclusion criteria were pre-specified for the therapeutic experiments: before the endpoint of the experiments, whenever mice lost more than 20% of their body weight, they were euthanized following the IACUC guidelines as a humane endpoint. Infected mice were assigned to four experimental groups: (i) a single dose T cell immunotherapy on day 28 p.i.; (ii) a single dose T cell immunotherapy on day 49 p.i.; (iii) a single dose of HSV-gD mRNA/LNP control immunotherapy; (iv) untreated; and an uninfected, untreated group. The T cell immunotherapy consisted of a combination of NSP-2, NSP-14, and Nucleoprotein mRNA/LNPs delivered at a total mRNA dose of 1 µg, administered intramuscularly in the thighs. Behavioral and cognitive tests and tissue collections were performed at different time points. Mice treated with a single dose on day 28 p.i. were evaluated behaviorally between days 42 and 54 p.i., and tissues were collected on day 54 p.i. for viral RNA quantification and lung T cell analysis. Mice treated with a single dose on day 49 p.i. were evaluated behaviorally between days 63 and 70 p.i., and tissues were collected on day 74 p.i. for viral RNA quantification and lung T cell analysis. Viral RNA copy numbers were detected by RT-qPCR in the indicated organs.

### SARS-CoV-2 Delta and Omicron strain-comparison study

To compare strain-dependent effects on Long COVID development and treatment, hACE2 transgenic mice were intranasally infected with the SARS-CoV-2 Delta variant B.1.617.2 (2 × 10^4^ pfu) or the Omicron variant KP.3 (2.5 × 10^5^ pfu) or were left uninfected. Note: a preliminary study with Omicron KP.3 demonstrated that higher dose than Delta was required to achieve comparable morbidity. Body weight was monitored on days 1-14, 28, and 56 post-infection, and viral titers were determined on days 2, 6, 10, 14, and 21 post-infection. T cell immunotherapy as a 1 µg total dose of a combination of NSP-2, NSP-14, and Nucleoprotein mRNA/LNPs was administered to the treated groups on day 28 post-infection. We performed behavioral and cognitive tests between days 42 and 48 post-infection and collected tissues on day 49 post-infection for viral RNA quantification and lung T cell analysis.

### Lung T cell isolation and flow cytometry

We collected lungs from mice at the indicated time points and prepared single-cell suspensions ^5, 14, 18^. Cells were stimulated *in vitro* with overlapping 15-mer peptide pools (1 µg/ml) from NSP-2, NSP-14, or Nucleoprotein, as described above for human PBMCs. Following stimulation, cells were stained for CD4 and CD8, together with markers of T cell function (CD69, GzmB, IFN-γ) and T cell exhaustion (PD-1, CTLA-4, LAG-3, TIGIT, TIM-3, CD39, EOMES, and TOX). Approximately 100,000 lymphocyte-gated events were acquired on a BD LSRFortessa X-20 and analyzed with FlowJo v10, using the gating strategy described above. Data are shown as the frequency of each marker within CD4⁺ and CD8⁺ T cells.

### Viral RNA quantification

RNA was extracted from the indicated tissues using TRIzol LS (Thermo Fisher Scientific) per the manufacturer’s instructions and quantified using a NanoDrop. SARS-CoV-2 viral RNA was detected by RT-qPCR using CDC-recommended ORF1ab-specific primers (forward: 5’-CCCTGTGGGTTTTACACTTAA-3’; reverse: 5’-ACGATTGTGCATCAGCTGA-3’) with the PowerUP SYBR Green Kit and QuantStudio 5 system (Thermo Fisher Scientific). Reactions (10 µL) contained 10 µM primers, 1.5 µL cDNA, 5 µL SYBR Green mix, and 2.5 µL molecular-grade water, and were cycled at 95°C for 3 minutes, then 45 cycles of 95°C for 5 seconds and 60°C for 30 seconds. Absolute viral copy numbers were quantified using an AmfiRNA Quant standard curve. Viral RNA was also quantified from oropharyngeal swabs and fecal samples collected at the indicated time points, expressed as viral RNA copy number per swab or per mg of feces, respectively.

### Tail Suspension Test

Depressive-like behavior was assessed and compared between treated and untreated LC mice using the tail suspension test (TST) ^54, 55, 56^. Mice were suspended by their tails and initially struggled to escape but eventually adopted a posture of immobility, interpreted as a sign of resignation to stress. The duration of immobility (or mobility) was recorded over 10 minutes and analyzed manually. Immobility is defined as the absence of movement (less than 10% of body area). Mobility times in TST tests are compared between groups of mice with LC that received immunotherapy and control mice with LC that received no treatment. Normal escape-oriented behaviors: sustained effort to escape. Abnormal depression-like behavior: immobility or short-lived effort.

### Three-chamber Sociability Test

Social behavior was assessed using the three-chamber Sociability Test ^57^. A test mouse was placed in the center chamber of the three-chamber apparatus. Doors opened to the right chamber with an empty cage and to the left chamber with a new sex-matched mouse. The test mouse could stay in the center chamber, go to the left chamber to explore the new mouse, or go to the right chamber to explore the empty cage. We measured the time spent in each chamber over the next 10 minutes. Normal behavior: more time spent exploring and socializing with the new mouse in the left chamber. Abnormal behavior was indicated by more time spent alone in the center chamber or in the right chamber with an empty cage.

### Three-chamber Social Novelty Test

Social memory and recognition were assessed using the three-chamber Social Novelty Test ^58^ ^59^. After a test mouse was exposed to a new mouse for ten minutes in the Sociability Test above, a novel mouse was placed in the empty cage on the right. The test mouse could now choose to stay in the center chamber, to go to the left chamber to explore the familiar mouse, or to go to the right chamber and explore the novel mouse. The time spent in each chamber was measured over 10 minutes. Normal behavior was characterized by more time spent exploring and socializing with the novel mouse in the right chamber. Abnormal behavior was characterized by more time spent alone in the center chamber or in the left chamber with the familiar mouse.

### Y Maze Test

Spatial working memory and cognitive flexibility were assessed using the Y Maze Test ^60, 61^. The test mouse was placed in the center of the Y Maze apparatus. Doors opened to the arms of the Y Maze apparatus, and the back-and-forth alternating movements between arms were recorded. Normal high alternation exploratory behavior: high % alternation. Abnormally low alternation behavior: low % alternation.

### Treadmill Endurance Test

Chronic fatigue-like endurance was assessed using an inclined, motorized treadmill divided into parallel running lanes, with a stationary shock grid at the rear of each lane. Mice were habituated to the apparatus during a 5-minute familiarization period. For testing, the belt was set in motion, and the total distance traveled by each mouse over a 30-minute session was recorded. Mice that were unable to keep pace with the belt slid back onto the shock grid at the rear of the lane and were considered exhausted. The total distance traveled served as a behavioral measure of sustained physical effort and was compared between groups of mice with LC that received the immunotherapy and control mice with LC that did not receive treatment.

### Statistics

Statistical analysis was performed using GraphPad Prism 10.0 software (GraphPad Software, La Jolla, CA). Nonparametric tests were used throughout this paper for statistical analysis. Data were expressed as the mean ± SD. Comparisons among groups were performed using the Mann-Whitney test (two-group comparisons). Two-tailed *P* values were reported, and *P* values <0.05 were considered significant.

## ACKNOWLEDGMENTS

Human blood and nasopharyngeal samples were provided by the UC Irvine Center for Clinical Research (CCR) and the Institute for Clinical & Translational Science (ICTS). We thank TechImmune, Inc. colleagues Gavin S. Herbert, Dr. James H. Cavanaugh, Dr. Daniel Gil, Christine Dwight, Chris Dedic, Nathan Wheeler, Dr. Greg Glenn, and Dr. Robert Redfield for their support of this project. We are thankful to the NIH Tetramer Core Facility for providing the tetramers used in this study.

## Supplementary Figures

**Figure S1. Experimental plan and gating strategy used for T cell analysis in recovered convalescent and Long COVID patients:** (**A**) Peripheral blood mononuclear cells were collected from Recovered Convalescent and Long COVID patients, and the frequency of T cells expressing different markers of function and exhaustion was determined. Lymphocytes were first identified based on Forward Scatter-Area (FSC-A) vs Side Scatter-Area (SSC-A) parameters. Doublets were excluded by gating on Forward Scatter-Height (FSC-H) vs FSC-A to select single cells. Dead cells were then excluded by viability staining, and live Aqua Zombie-negative cells were selected. The lymphocyte population was subsequently separated based on CD4 and CD8 expression. HLA-DRB1*01 tetramer-positive CD4⁺ T cells and HLA-A*02:01 tetramer-positive CD8⁺ T cells were identified within the respective CD4⁺ and CD8⁺ T cell populations. (**B**) Gating Strategy for human peripheral blood mononuclear cells for analysis of T cell phenotype and functional responses in Recovered Convalescent and LC patients shown as open rectangles.

**Figure S2. Comparison of SARS-CoV-2-specific CD4^+^ and CD8^+^ T cells in LC patients vs. RC individuals:** (**A**) indicates the number of patients included for each antigen-specific analysis. To determine the frequency, function, and exhaustion of SARS-CoV-2 antigen-specific CD4^+^ and CD8^+^ T cells, PBMCs were collected and stimulated for 48 hours with a mixture of overlapping peptide pools (1 µg/ml) from the SARS-CoV-2 NSP-2 and NSP-14 and Nucleoprotein, to stimulate both CD4⁺ and CD8⁺ T cell responses. Following stimulation, antigen-specific CD4^+^ and CD8^+^ T cells were stained with a mixture of NSP-14- and Nucleoprotein-specific Class I and Class II tetramers and then analyzed by flow cytometry for the indicated markers of T cell function and exhaustion, panels **B** and **C**, respectively. Data are shown as the average frequencies of IFN-γ, GzmB, PD-1, TIGIT, or TIM-3-expressing CD4^+^ and CD8^+^ T cells specific to SARS-CoV-2 antigens detected in 1 × 10^6^ PBMCs from LC patients vs. RC individuals. (**D**) Shows average frequencies of CD69^+^CD8^+^ T_RM_-like cells, CXCR3^+^CD8^+^ T_RM_-like cells, CD103^+^CD8^+^ T_RM_-like cells, and IL7R^+^CD8^+^ T_RM_-like cells in PBMCs (1 × 10^6^ cells per well) from LC patients and RC individuals. Shown are virus-specific CD8^+^ T**_RM_**-like cells. The bar graphs show the mean percentage (±SD) of functional and dysfunctional T cells detected from LC patients and RC individuals. Differences in T cell function and exhaustion markers between groups were determined by the Mann-Whitney test and considered statistically significant at *P* < 0.05 ‘*’, *P* < 0.01 ‘**’, *P* < 0.001 ‘***’, *P* < 0.0001 ‘****’.

**Figure S3. Body weight changes and viral shedding in hACE2 mice infected with the SARS-CoV-2 Delta variant:** hACE2 transgenic mice were inoculated intranasally with 2 × 10^2^, 2 × 10^3^, 2 × 10^4^, or 2 × 10^5^ pfu of the SARS-CoV-2 Delta variant B.1.617.2, or left uninfected. (**A**) Percent body weight was recorded over days 0-36 post-infection (*P* = 0.0006). (**B**) Viral RNA copy number measured in oropharyngeal swabs on days 3, 6, 9, 15, 21, 28, and 35 post-infection (*P* < 0.0001). (**C**) Viral RNA copy number per mg of feces measured on the same days (*P* = 0.0378). Data are shown as the mean ±SEM from n = 5 mice per group.

**Figure S4. Exhaustion of NSP-2-specific T cells in the lungs of hACE2 mice infected with the SARS-CoV-2 Delta variant:** hACE2 transgenic mice were inoculated intranasally with 2 × 10^2^, 2 × 10^3^, 2 × 10^4^, or 2 × 10^5^ pfu of the SARS-CoV-2 Delta variant B.1.617.2, or left uninfected. Lungs were collected on day 36 post-infection, and single-cell suspensions were prepared and stimulated *in vitro* with overlapping 15-mer peptide pools from NSP-2. (**A**) Frequencies of CD4⁺ T cells expressing the exhaustion and immune-checkpoint markers PD-1, CTLA-4, LAG-3, TIGIT, TIM-3, and CD39, and the exhaustion-associated transcription factors EOMES and TOX. (**B**) Frequencies of CD8⁺ T cells expressing the same markers. Data are represented as mean ±SEM from n = 5 mice per group. Statistical significance was determined by unpaired two-tailed Student’s t-test (*P* < 0.05 ‘*’, *P* < 0.01 ‘**’, *P* < 0.001 ‘***’, *P* < 0.0001 ‘****’, ns = not significant).

**Figure S5. Exhaustion of Nucleoprotein-specific T cells in the lungs of hACE2 mice infected with the SARS-CoV-2 Delta variant:** hACE2 transgenic mice were inoculated intranasally with 2 × 10^2^, 2 × 10^3^, 2 × 10^4^, or 2 × 10^5^ pfu of the SARS-CoV-2 Delta variant B.1.617.2, or left uninfected. Lungs were collected on day 36 post-infection, and single-cell suspensions were prepared and stimulated *in vitro* with overlapping 15-mer peptide pools from Nucleoprotein. (**A**) Frequencies of CD4⁺ T cells expressing the exhaustion and immune-checkpoint markers PD-1, CTLA-4, LAG-3, TIGIT, TIM-3, and CD39, and the exhaustion-associated transcription factors EOMES and TOX. (**B**) Frequencies of CD8⁺ T cells expressing the same markers. Data are represented as mean ± SEM from n = 5 mice per group. Statistical significance was determined by unpaired two-tailed Student’s t-test (*P* < 0.05 ‘*’, *P* < 0.01 ‘**’, *P* < 0.001 ‘***’, *P* < 0.0001 ‘****’, ns = not significant).

**Figure S6. Behavioral, memory, cognitive and physical endurance tests used to evaluate LC symptoms:** (**A**) Tail Suspension Test (TST): Treated and untreated mice were suspended by their tails and initially struggled to escape, but eventually adopted a posture of immobility, which was interpreted as a sign of resignation to stress. The duration of mobility was recorded over 10 minutes and analyzed manually. The state of immobility is defined by the absence of movement (less than 10% body area). The mobility times in TST tests is compared between groups of mice with LC who received immunotherapy and control mice with LC who received no treatment. Normal escape-oriented behaviors: sustained effort to escape. Abnormal depression-like behavior: immobility or short-lived effort. (**B**) Sociability Test. A test mouse was placed in the center chamber. Doors opened to the right chamber with an empty cage and to the left chamber with a new sex-matched mouse. The test mouse could choose to stay in the center chamber, to go to the left chamber to explore a new mouse, or to the right chamber. The time spent in each chamber was measured over the next 10 minutes. Normal behavior: more time spent exploring and socializing with the new mouse in the left chamber. Abnormal behavior more time spent alone in the center chamber or in the right chamber with the empty cage. (**C**) Social Novelty Test. After a test mouse was exposed to a new mouse for ten minutes in the Sociability Test above, a novel mouse was placed in the empty cage on the right. The test mouse could now choose to stay in the center chamber, to go to the left chamber to explore the familiar mouse, or to go to the right chamber and explore the novel mouse. The time spent in each chamber was measured over the next 10 minutes. Normal behavior showed more time spent exploring and socializing with the novel mouse in the right chamber. Abnormal behavior showed more time spent alone in the center chamber or in the left chamber with the familiar mouse. (**D**) The Y Maze Test. The test mouse was placed in the center of the Y Maze. Doors opened to the arms of Y Maze and the back-and-forth alternating movements between chambers were recorded. Normal high alternation exploratory behavior: high % alternation. Abnormally low alternation behavior: low % alternation. (**E**) Treadmill Endurance Test: Test mice were placed on an inclined, motorized treadmill divided into parallel running lanes, with a stationary shock grid at the rear of each lane. Mice were first habituated to the apparatus during a 5-minute familiarization period. For testing, the belt was set in motion and the distance traveled by each test mouse over a 30-minute session was recorded. Normal behavior: sustained running, with mice keeping pace with the belt and maintaining their position in the running area of the lane for the full session. Abnormal fatigue-like behavior: early exhaustion, with mice unable to keep pace with the belt, sliding back onto the shock grid at the rear of the lane, and traveling a markedly shorter distance.

**Figure S7. Timeline for infection, immunotherapy, symptom testing and immunological and virological assays in hACE2 mice with LC:** T cell immunotherapy included an mRNA/LNP formulation expressing NSP-2, NSP-14, and Nucleoprotein antigens. hACE2 transgenic mice were intranasally infected on day 0 with SARS-CoV-2 Delta variant B.1.617.2 (2 × 10^4^ pfu each) or uninfected (control). There were five experimental groups comprising of (i) Infected and single-dose T cell immunotherapy on Day 28 p.i., (ii) Infected and single-dose T cell immunotherapy on Day 49 p.i (iii) Infected and treated with an irrelevant HSV-gD immunotherapy on Day 28 p.i., (iv) Infected and non-immunized, and (v) non-infected and non-immunized. The severity of LC symptoms was monitored using several behavioral and cognitive tests, (the Tail Suspension Test, Sociability Test, Social Novelty Test, Y Maze Test, and Treadmill Endurance Test) performed at the different time points shown. Various organs were collected from all animals at the indicated time points and tested for persistent viral reservoirs by qPCR. The frequencies of functional and exhausted NSP-2, NSP-14, and Nucleoprotein-specific tissue-resident CD4^+^ and CD8^+^ T cells in the lungs were measured by flow cytometry.

**Figure S8. Comparison of SARS-CoV-2 Delta and Omicron variants in the hACE2 mice:** Mice were infected and treated as described in Material and Methods. Flow cytometric quantification of lung-isolated CD4^+^ and CD8^+^ T cells on day 54 post-infection from infected mice treated with immunotherapy or untreated, evaluated upon *in vitro* stimulation with peptides from SARS-CoV-2 proteins NSP-2, NSP-14, or Nucleoprotein. (**A**) Frequencies of functional effector and memory phenotypes, including early activation (CD69), cytotoxicity (GzmB), inflammatory cytokine production (IFN-γ), and effector memory T cell differentiation (T_EM_; CD44^+^CD62L^-^). (**B**) Expression profiles of dysfunction markers, including immune checkpoint receptors (PD-1, CTLA-4, LAG-3, TIGIT, TIM-3, CD39) and exhaustion-associated transcription factors (EOMES, TOX). Data are represented as mean ± SEM. Statistical significance was determined by unpaired two-tailed Student’s t-test (*P* < 0.05 ‘*’, *P* < 0.01 ‘**’, *P* < 0.001 ‘***’, ns = not significant).

**Figure S9. Immunotherapy of hACE2 mice infected with SARS-CoV-2 Delta or Omicron variants:** Behavioral performance and organ viral loads were compared in hACE2 mice infected with SARS-CoV-2 Delta strain B.1.617.2 or Omicron strain KP.3, without treatment or treated with T cell Immunotherapy. Uninfected, untreated mice served as controls. Depression-like activity was expressed as total mobile time (seconds) in (**A**) Delta-infected and (**F**) Omicron-infected mice. Sociability was measured using a three-chamber Sociability Test, expressed as time spent (seconds) in the chambers containing the new mouse, the test mouse, or the empty cage, in Delta-(**B**) and Omicron-(**G**) infected mice. Social Novelty Test measured the time spent (seconds) in the chambers containing the familiar mouse, the test mouse, or the novel mouse, in Delta-(**C**) and Omicron-(**H**) infected mice. Spontaneous alternation in the Y Maze Test, expressed as percentage of alternations, in Delta-(**D**) and Omicron-(**I**) infected mice. Tissue-specific viral titer at 54 days post-infection (DPI) was expressed as viral RNA copy number per mg of tissue (log_10_ scale) in brain, lungs, gut, heart, and liver of Delta-(**E**) and Omicron-(**J**) infected mice. Data are presented as mean ± SD from 5 mice per group. Statistical significance was determined by the Mann-Whitney test. *P* < 0.01 ‘**’, *P* < 0.001 ‘***’, *P* < 0.0001 ‘****’.

**Figure S10. Virus-specific immunotherapy as a strategy for treating LC:** Patients with LC harbor can persistent SARS-CoV-2 virus or vRNA reservoirs across multiple organs, including the brain, lungs, heart, liver, kidneys, and gut. This viral persistence is (1) associated with a dysfunctional T cell compartment characterized by reduced frequencies of functional CD4⁺ and CD8⁺ T cells and an expansion of exhausted T cell populations; and (2) drives a spectrum of chronic LC symptoms, including neurological manifestations (brain fog, memory loss, depression, anxiety, and social withdrawal), systemic fatigue and weakness (Left Panel). As a therapeutic intervention, the mRNA/LNP-based T cell-targeted immunotherapy expressing the highly conserved SARS-CoV-2 proteins NSP-2, NSP-14, and Nucleoprotein is administered intramuscularly to boost the antiviral CD4⁺ and CD8⁺ T cell responses (Center Panel). Following immunotherapy, antigen-specific functional CD4⁺ and CD8⁺ T cells targeting NSP-2, NSP-14, and Nucleoprotein are expanded and reduce the levels of persistent viral and viral RNA reservoirs, thereby eliminating the root cause of LC. This restoration of functional antiviral T cell immunity, accompanied by a reduction in exhausted T cell frequencies, is associated with the resolution of LC symptoms (Right Panel). The illustration is created using BioRender.

**Table S1. Characteristics of the study cohorts**. Demographics and clinical characteristics of Recovered Convalescent individuals, who cleared acute infection and never progressed into LC, and patients with a broad range of LC phenotypes enrolled in this study are described in **Fig. 1**. LC patients were defined by at least three symptoms, as we and others have described ^1^ ^4^ ^2^ ^3^.

**Table S2. Characteristics of the study cohorts**. Demographics and clinical characteristics of Recovered Convalescent individuals, who cleared acute infection and never progressed into LC, and patients with a broad range of LC phenotypes enrolled in this study are described in **Fig. S2**. LC patients were defined by at least three symptoms, as we and others have described ^1^ ^4^ ^2^ ^3^.

