## Supplemental Figures 1 to 10 for "Antiviral T Cell-Targeted Immunotherapy for the Treatment of Long COVID"

**A** **Experimental Plan**

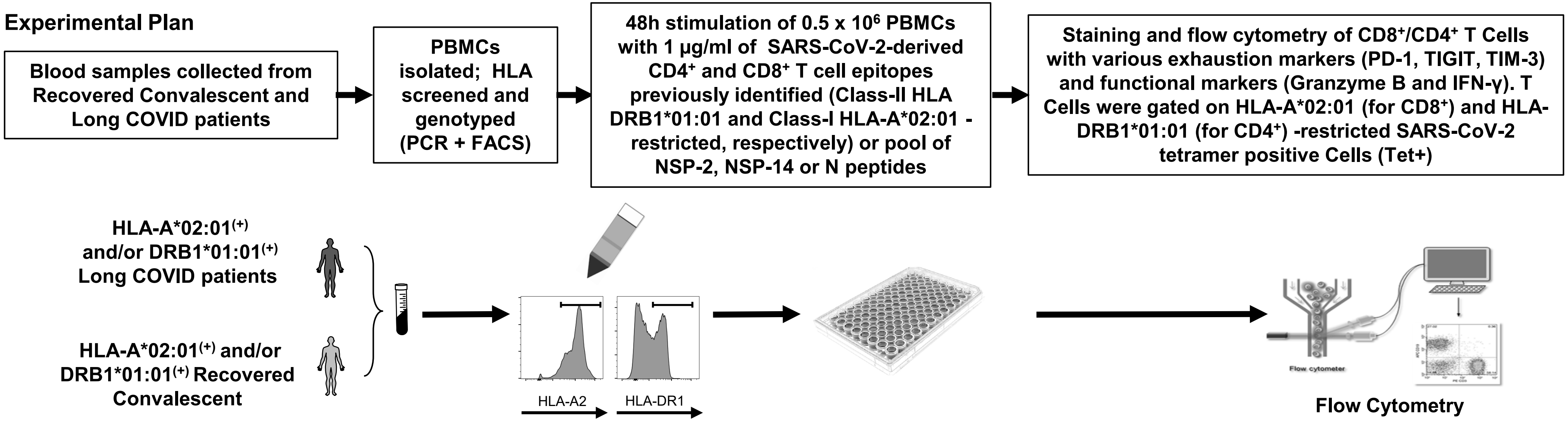


**B** **Gating Strategy**

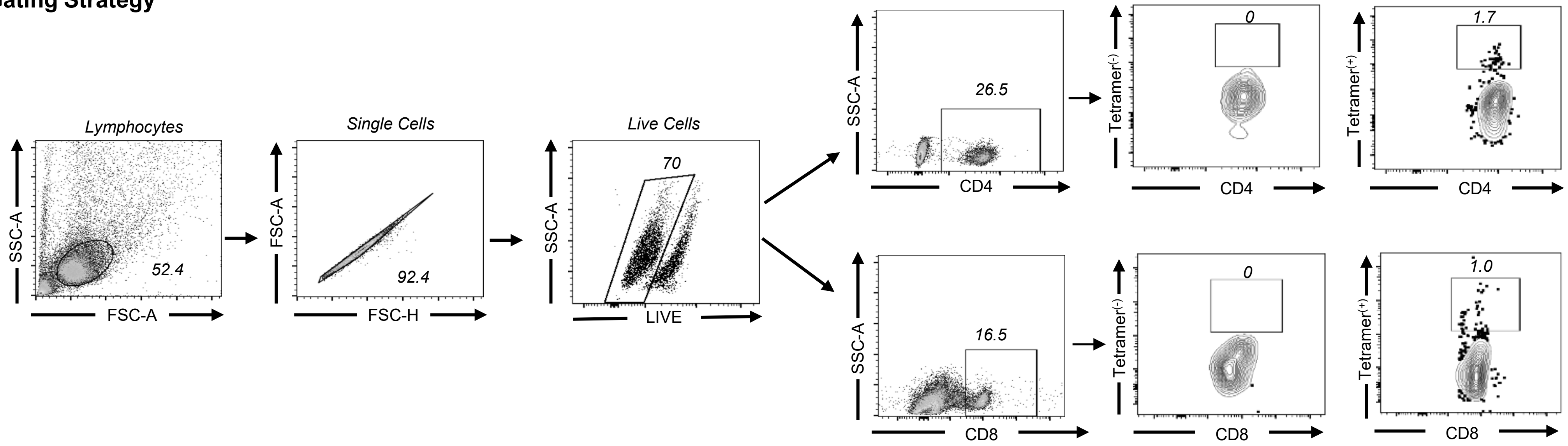

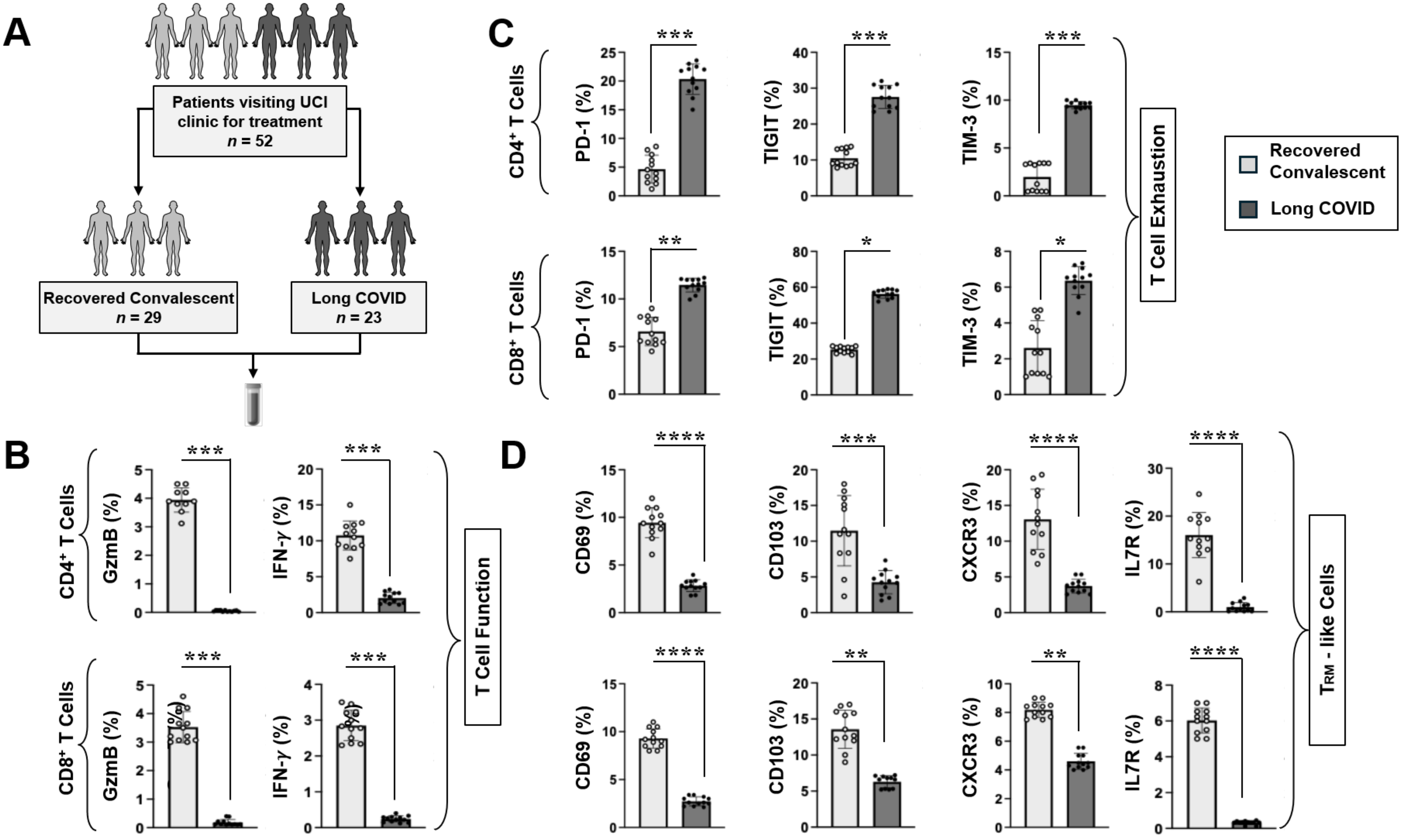


A
Patients visiting UCI clinic for treatment
$n$ = 52
Recovered Convalescent
$n$ = 29
Long COVID
$n$ = 23

B
T Cell Function
$CD4^+$ T Cells
GzmB (%)
5 4 3 2 1 0
***
IFN-$\gamma$ (%)
20 15 10 5 0
***
$CD8^+$ T Cells
GzmB (%)
5 4 3 2 1 0
***
IFN-$\gamma$ (%)
4 3 2 1 0
***

C
T Cell Exhaustion
$CD4^+$ T Cells
PD-1 (%)
25 20 15 10 5 0
***
TIGIT (%)
40 30 20 10 0
***
TIM-3 (%)
15 10 5 0
***
$CD8^+$ T Cells
PD-1 (%)
15 10 5 0
**
TIGIT (%)
80 60 40 20 0
*
TIM-3 (%)
8 6 4 2 0
*
Recovered Convalescent
Long COVID

D
$T_{RM}$ - like Cells
CD69 (%)
15 10 5 0
****
CD103 (%)
20 15 10 5 0
***
CXCR3 (%)
20 15 10 5 0
****
IL7R (%)
30 20 10 0
****
CD69 (%)
15 10 5 0
****
CD103 (%)
20 15 10 5 0
**
CXCR3 (%)
10 8 6 4 2 0
**
IL7R (%)
8 6 4 2 0
****

Prakash et al Supplemental Figure S3

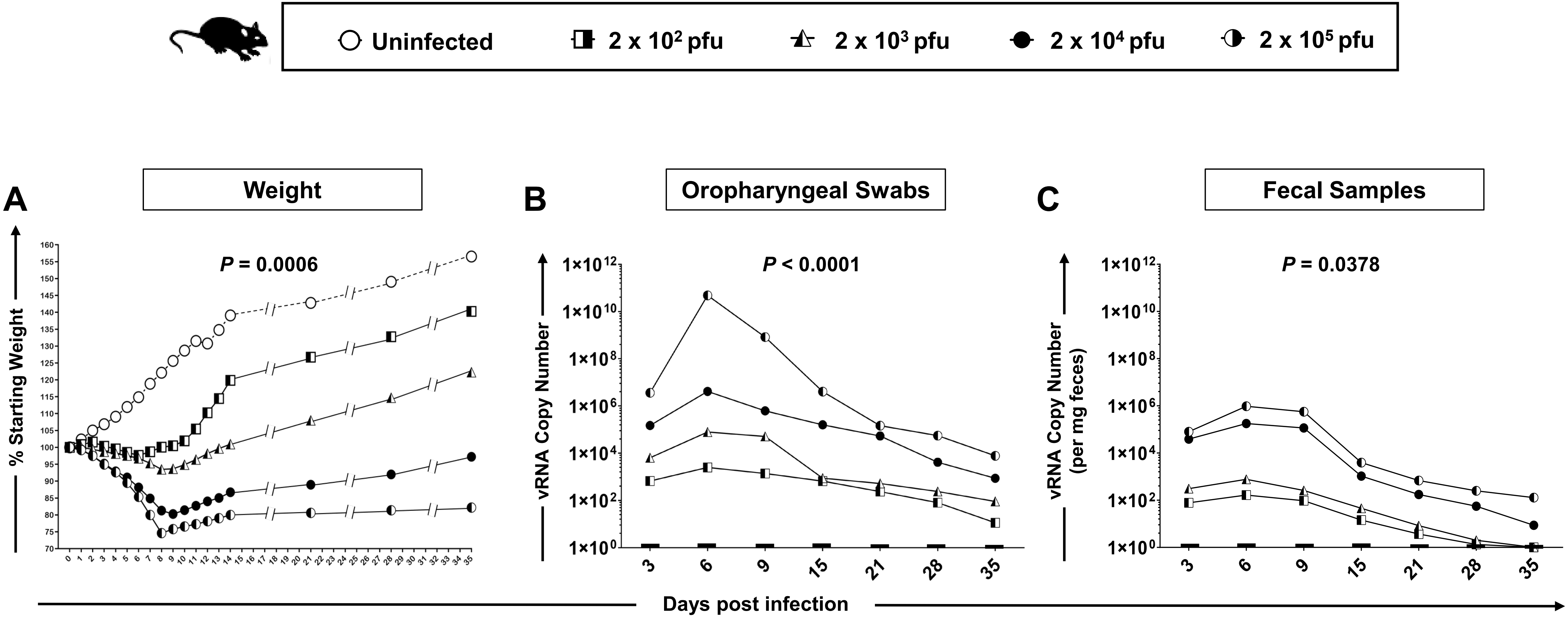

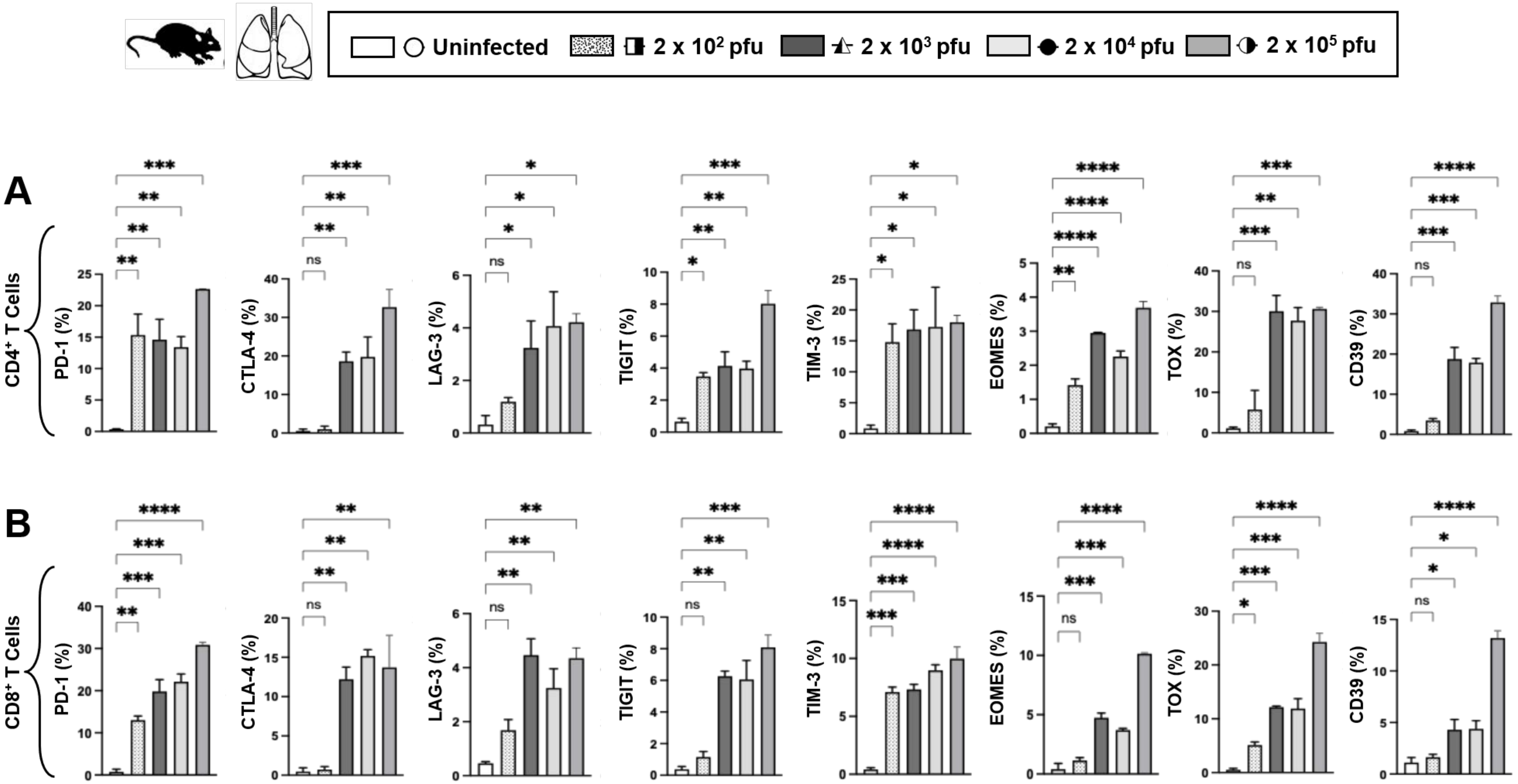

Uninfected
$2 \times 10^2$ pfu
$2 \times 10^3$ pfu
$2 \times 10^4$ pfu
$2 \times 10^5$ pfu
A
$CD4^+$ T Cells
PD-1 (%)
0 5 10 15 20 25
** ** ** ***
CTLA-4 (%)
0 10 20 30 40
ns ** ** ***
LAG-3 (%)
0 2 4 6
ns * * *
TIGIT (%)
0 2 4 6 8 10
* ** ** ***
TIM-3 (%)
0 5 10 15 20 25
* * * *
EOMES (%)
0 1 2 3 4 5
** **** **** ****
TOX (%)
0 10 20 30 40
ns *** ** ***
CD39 (%)
0 10 20 30 40
ns *** *** ****
B
$CD8^+$ T Cells
PD-1 (%)
0 10 20 30 40
** *** *** ****
CTLA-4 (%)
0 5 10 15 20
ns ** ** **
LAG-3 (%)
0 2 4 6
ns ** ** **
TIGIT (%)
0 2 4 6 8 10
ns ** ** ***
TIM-3 (%)
0 5 10 15
*** *** **** ****
EOMES (%)
0 5 10 15
ns *** *** ****
TOX (%)
0 10 20 30
* *** *** ****
CD39 (%)
0 5 10 15
ns * * ****

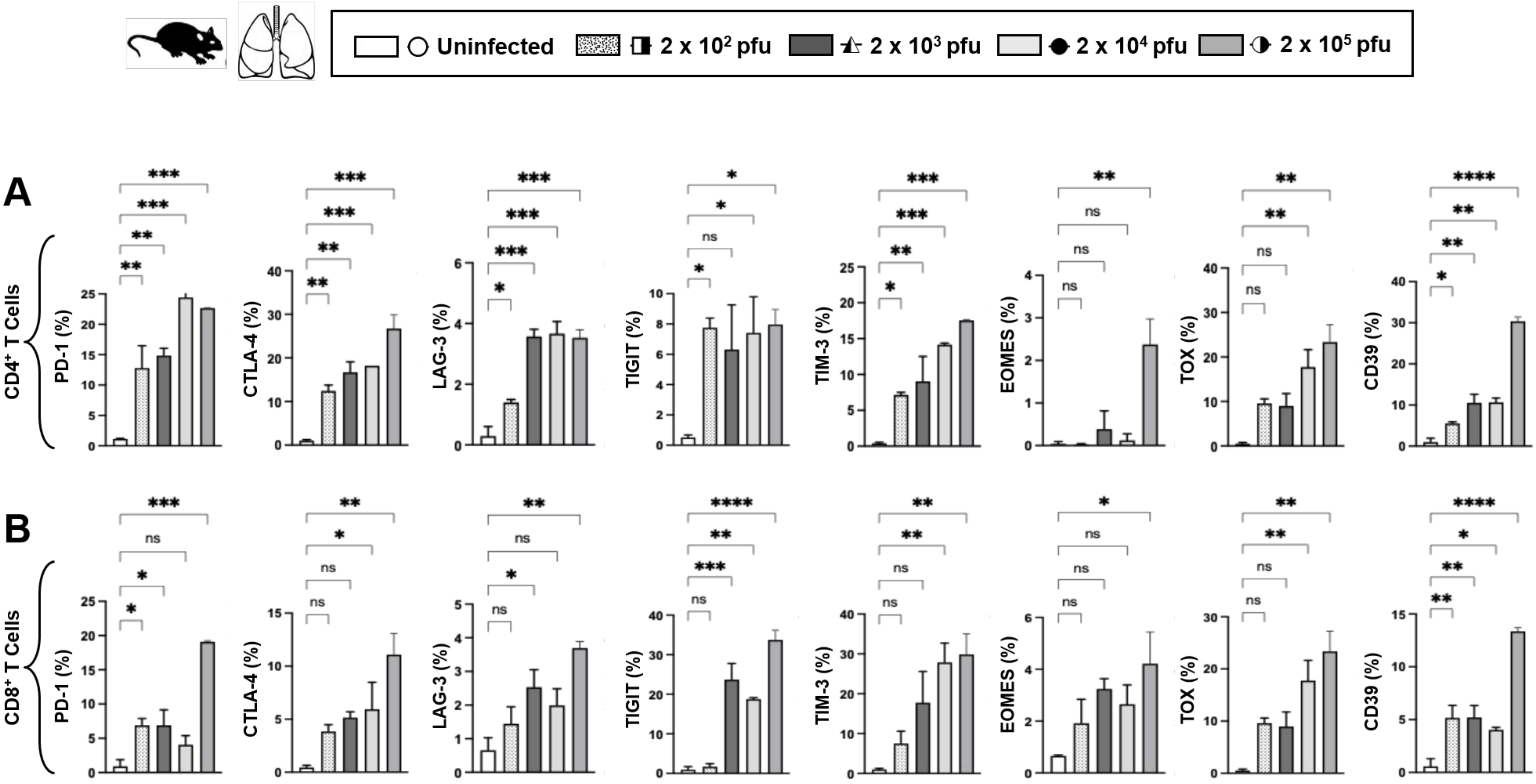

Uninfected
$2 \times 10^2$ pfu
$2 \times 10^3$ pfu
$2 \times 10^4$ pfu
$2 \times 10^5$ pfu
A
$CD4^+$ T Cells
PD-1 (%)
0 5 10 15 20 25
** ** *** ***
CTLA-4 (%)
0 10 20 30 40
** ** *** ***
LAG-3 (%)
0 2 4 6
* *** *** ***
TIGIT (%)
0 2 4 6 8 10
* ns * *
TIM-3 (%)
0 5 10 15 20 25
* ** *** ***
EOMES (%)
0 1 2 3 4
ns ns ns **
TOX (%)
0 10 20 30 40
ns ns ** **
CD39 (%)
0 10 20 30 40
* ** ** ****
B
$CD8^+$ T Cells
PD-1 (%)
0 5 10 15 20 25
* * ns ***
CTLA-4 (%)
0 5 10 15
ns ns * **
LAG-3 (%)
0 1 2 3 4 5
ns * ns **
TIGIT (%)
0 10 20 30 40
ns *** ** ****
TIM-3 (%)
0 10 20 30 40
ns ns ** **
EOMES (%)
0 2 4 6
ns ns ns *
TOX (%)
0 10 20 30
ns ns ** **
CD39 (%)
0 5 10 15
** ** * ****

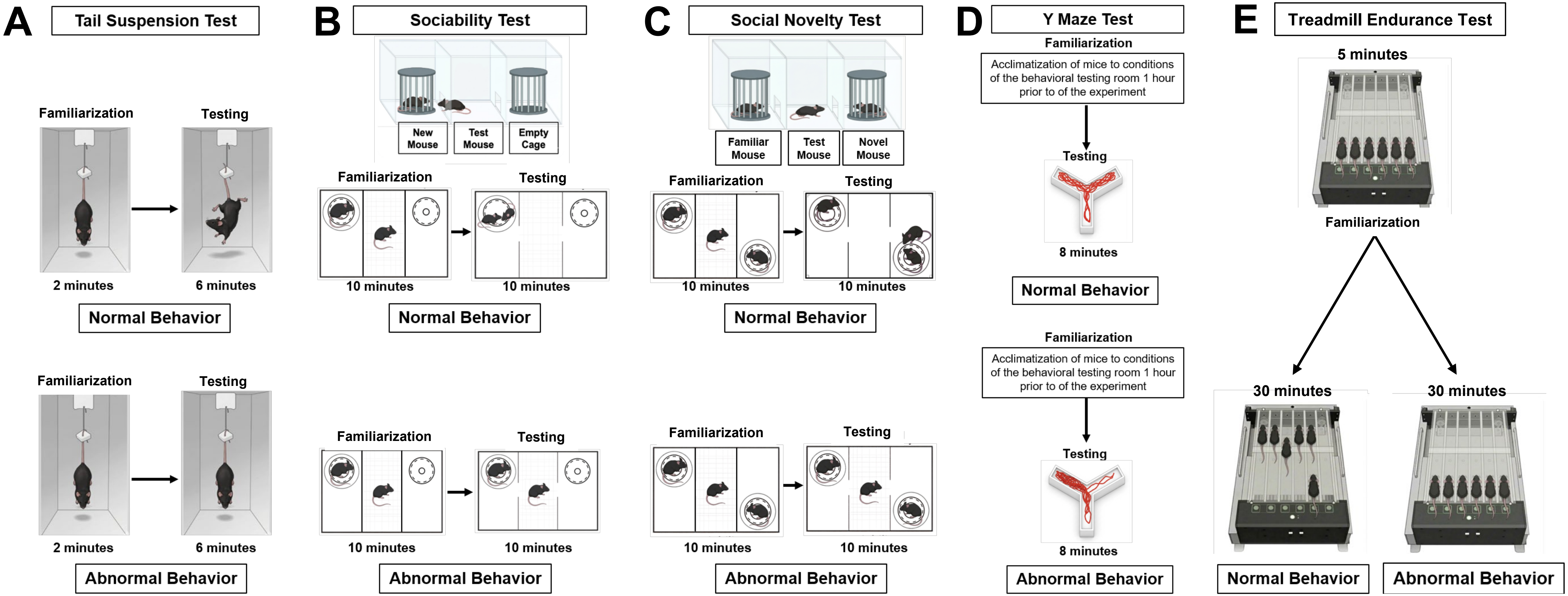


A
Tail Suspension Test
Familiarization
Testing
2 minutes
6 minutes
Normal Behavior
Familiarization
Testing
2 minutes
6 minutes
Abnormal Behavior

B
Sociability Test
New Mouse
Test Mouse
Empty Cage
Familiarization
Testing
10 minutes
10 minutes
Normal Behavior
Familiarization
Testing
10 minutes
10 minutes
Abnormal Behavior

C
Social Novelty Test
Familiar Mouse
Test Mouse
Novel Mouse
Familiarization
Testing
10 minutes
10 minutes
Normal Behavior
Familiarization
Testing
10 minutes
10 minutes
Abnormal Behavior

D
Y Maze Test
Familiarization
Acclimatization of mice to conditions of the behavioral testing room 1 hour prior to of the experiment
Testing
8 minutes
Normal Behavior
Familiarization
Acclimatization of mice to conditions of the behavioral testing room 1 hour prior to of the experiment
Testing
8 minutes
Abnormal Behavior

E
Treadmill Endurance Test
5 minutes
Familiarization
30 minutes
Normal Behavior
30 minutes
Abnormal Behavior

Prakash et al Supplemental Figure S7

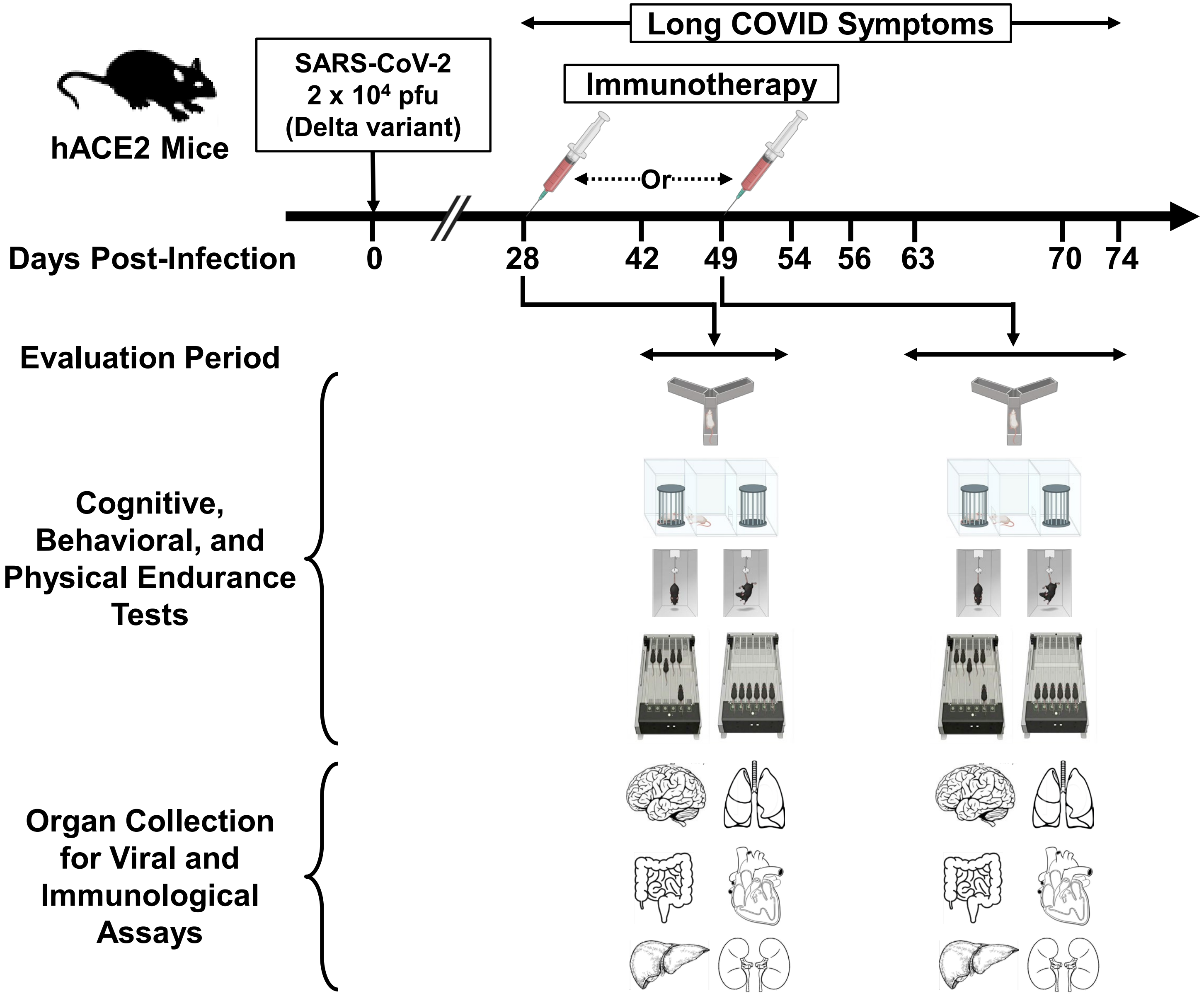

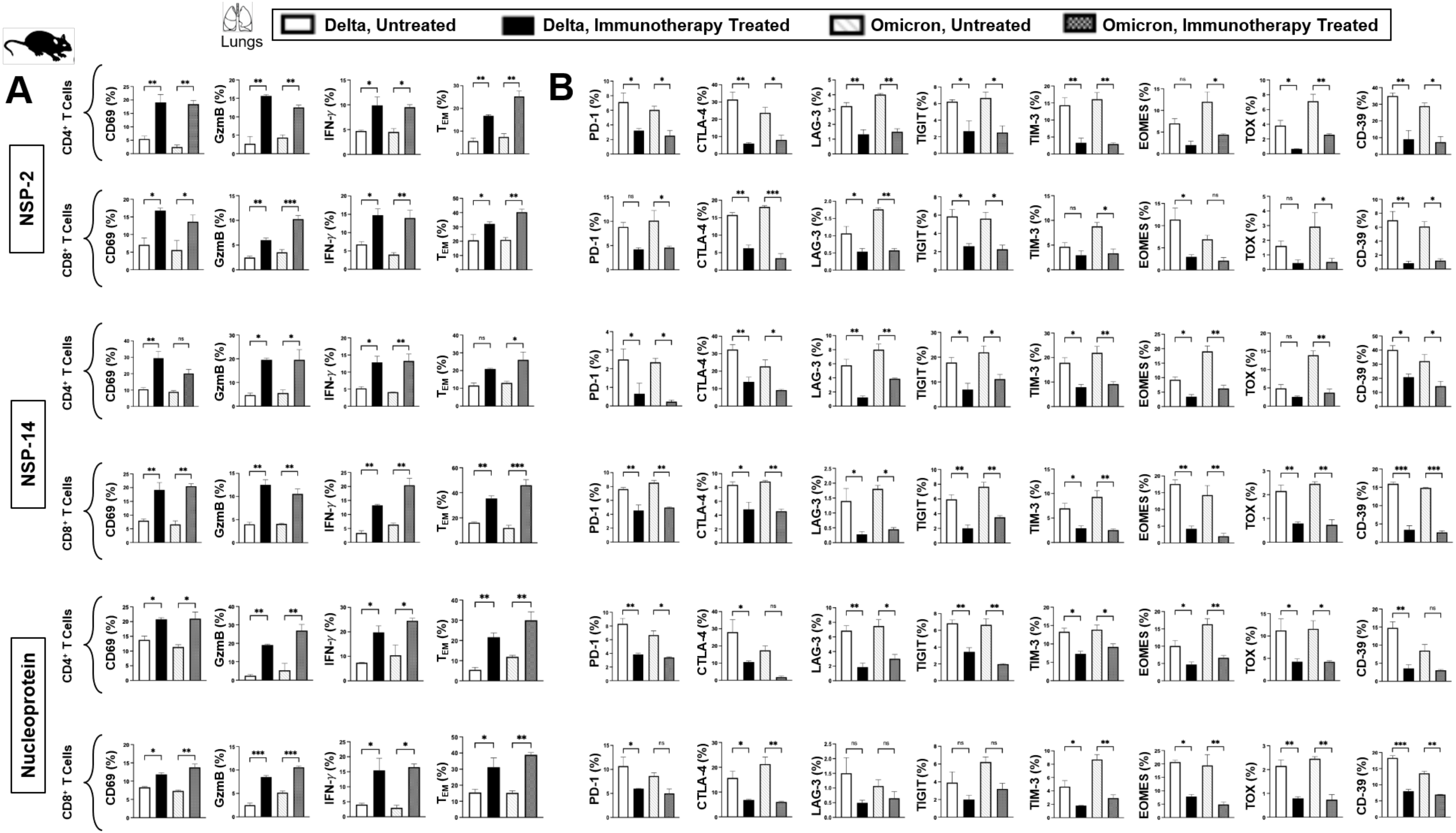


Lungs
Delta, Untreated
Delta, Immunotherapy Treated
Omicron, Untreated
Omicron, Immunotherapy Treated
A
B
NSP-2
$CD4^+$ T Cells
CD69 (%)
GzmB (%)
IFN-$\gamma$ (%)
$T_{EM}$ (%)
PD-1 (%)
CTLA-4 (%)
LAG-3 (%)
TIGIT (%)
TIM-3 (%)
EOMES (%)
TOX (%)
CD-39 (%)
$CD8^+$ T Cells
CD69 (%)
GzmB (%)
IFN-$\gamma$ (%)
$T_{EM}$ (%)
PD-1 (%)
CTLA-4 (%)
LAG-3 (%)
TIGIT (%)
TIM-3 (%)
EOMES (%)
TOX (%)
CD-39 (%)
NSP-14
$CD4^+$ T Cells
CD69 (%)
GzmB (%)
IFN-$\gamma$ (%)
$T_{EM}$ (%)
PD-1 (%)
CTLA-4 (%)
LAG-3 (%)
TIGIT (%)
TIM-3 (%)
EOMES (%)
TOX (%)
CD-39 (%)
$CD8^+$ T Cells
CD69 (%)
GzmB (%)
IFN-$\gamma$ (%)
$T_{EM}$ (%)
PD-1 (%)
CTLA-4 (%)
LAG-3 (%)
TIGIT (%)
TIM-3 (%)
EOMES (%)
TOX (%)
CD-39 (%)
Nucleoprotein
$CD4^+$ T Cells
CD69 (%)
GzmB (%)
IFN-$\gamma$ (%)
$T_{EM}$ (%)
PD-1 (%)
CTLA-4 (%)
LAG-3 (%)
TIGIT (%)
TIM-3 (%)
EOMES (%)
TOX (%)
CD-39 (%)
$CD8^+$ T Cells
CD69 (%)
GzmB (%)
IFN-$\gamma$ (%)
$T_{EM}$ (%)
PD-1 (%)
CTLA-4 (%)
LAG-3 (%)
TIGIT (%)
TIM-3 (%)
EOMES (%)
TOX (%)
CD-39 (%)

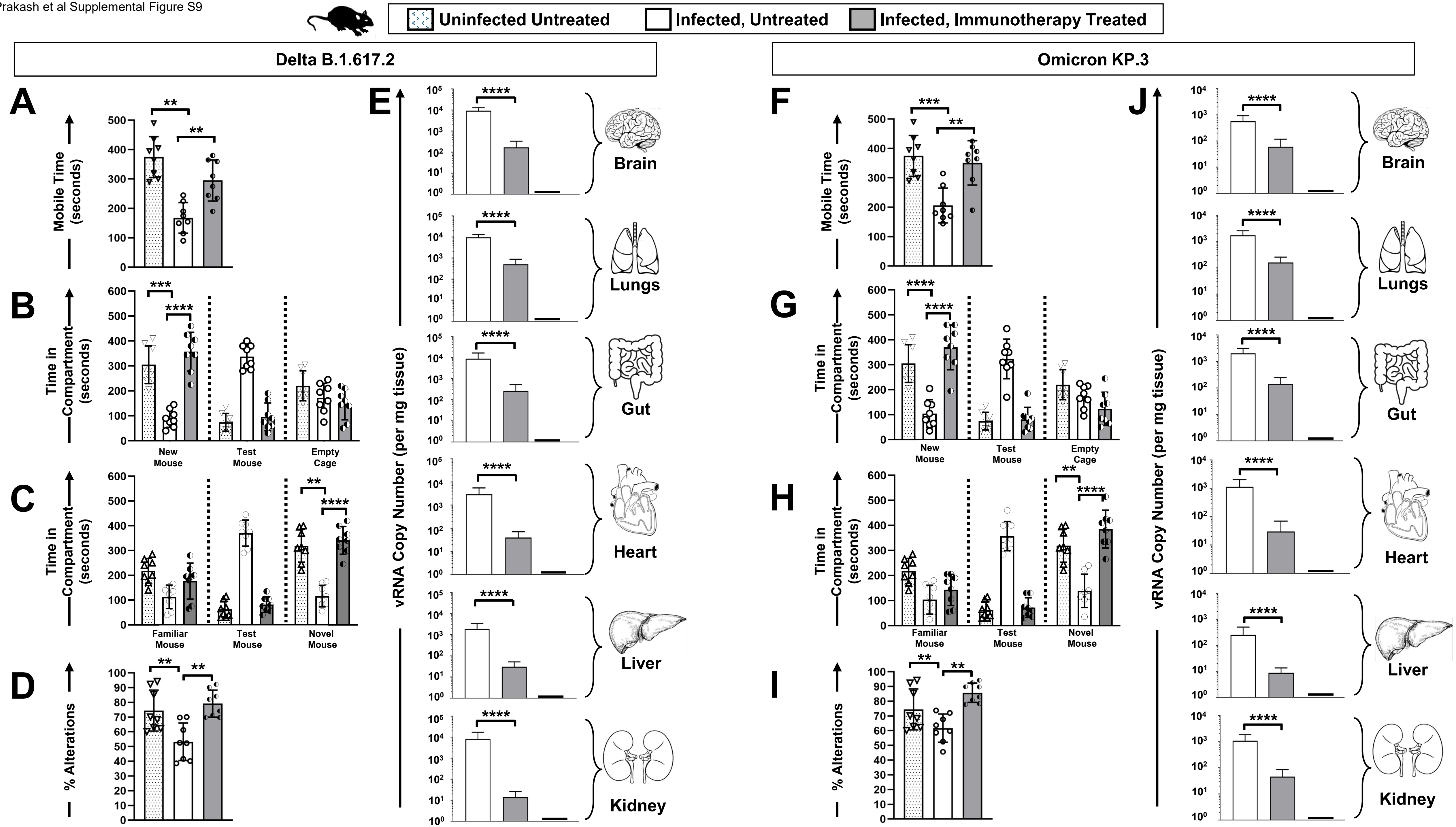

Uninfected Untreated
Infected, Untreated
Infected, Immunotherapy Treated
Delta B.1.617.2
A
Mobile Time (seconds)
500
400
300
200
100
0
**
**
B
Time in Compartment (seconds)
600
500
400
300
200
100
0
***
****
New Mouse
Test Mouse
Empty Cage
C
Time in Compartment (seconds)
600
500
400
300
200
100
0
**
****
Familiar Mouse
Test Mouse
Novel Mouse
D
% Alterations
100
90
80
70
60
50
40
30
20
10
0
**
**
E
vRNA Copy Number (per mg tissue)
$10^5$ $10^4$ $10^3$ $10^2$ $10^1$ $10^0$
****
Brain
$10^5$ $10^4$ $10^3$ $10^2$ $10^1$ $10^0$
****
Lungs
$10^5$ $10^4$ $10^3$ $10^2$ $10^1$ $10^0$
****
Gut
$10^5$ $10^4$ $10^3$ $10^2$ $10^1$ $10^0$
****
Heart
$10^5$ $10^4$ $10^3$ $10^2$ $10^1$ $10^0$
****
Liver
$10^5$ $10^4$ $10^3$ $10^2$ $10^1$ $10^0$
****
Kidney
Omicron KP.3
F
Mobile Time (seconds)
500
400
300
200
100
0
***
**
G
Time in Compartment (seconds)
600
500
400
300
200
100
0
****
****
New Mouse
Test Mouse
Empty Cage
H
Time in Compartment (seconds)
600
500
400
300
200
100
0
**
****
Familiar Mouse
Test Mouse
Novel Mouse
I
% Alterations
100
90
80
70
60
50
40
30
20
10
0
**
**
J
vRNA Copy Number (per mg tissue)
$10^4$ $10^3$ $10^2$ $10^1$ $10^0$
****
Brain
$10^4$ $10^3$ $10^2$ $10^1$ $10^0$
****
Lungs
$10^4$ $10^3$ $10^2$ $10^1$ $10^0$
****
Gut
$10^4$ $10^3$ $10^2$ $10^1$ $10^0$
****
Heart
$10^4$ $10^3$ $10^2$ $10^1$ $10^0$
****
Liver
$10^4$ $10^3$ $10^2$ $10^1$ $10^0$
****
Kidney

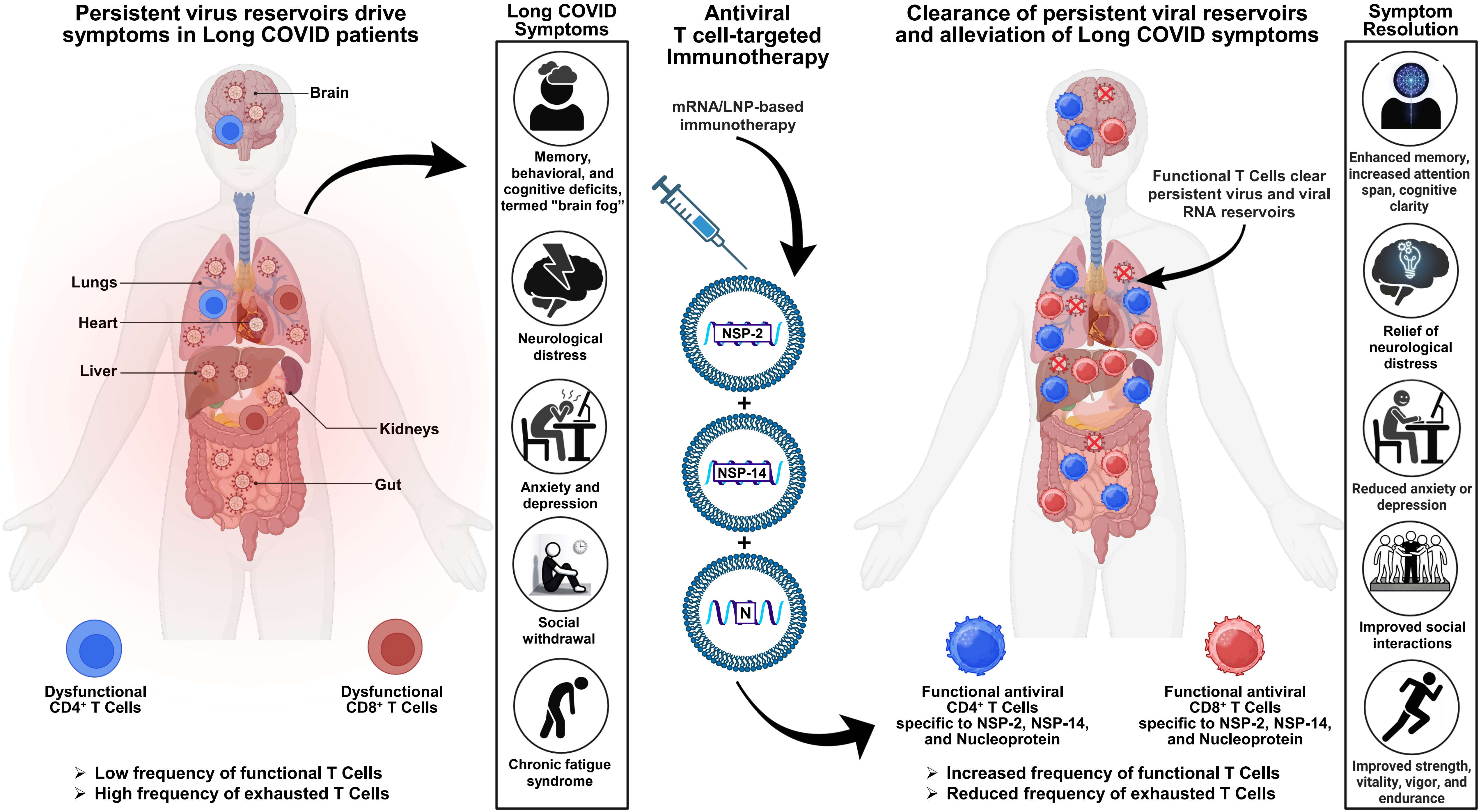
Persistent virus reservoirs drive symptoms in Long COVID patients
Brain
Lungs
Heart
Liver
Kidneys
Gut
Dysfunctional $CD4^+$ T Cells
Dysfunctional $CD8^+$ T Cells
➢ Low frequency of functional T Cells
➢ High frequency of exhausted T Cells
Long COVID Symptoms
Memory, behavioral, and cognitive deficits, termed "brain fog”
Neurological distress
Anxiety and depression
Social withdrawal
Chronic fatigue syndrome
Antiviral T cell-targeted Immunotherapy
mRNA/LNP-based immunotherapy
NSP-2
+
NSP-14
+
N
Clearance of persistent viral reservoirs and alleviation of Long COVID symptoms
Functional T Cells clear persistent virus and viral RNA reservoirs
Functional antiviral $CD4^+$ T Cells specific to NSP-2, NSP-14, and Nucleoprotein
Functional antiviral $CD8^+$ T Cells specific to NSP-2, NSP-14, and Nucleoprotein
➢ Increased frequency of functional T Cells
➢ Reduced frequency of exhausted T Cells
Symptom Resolution
Enhanced memory, increased attention span, cognitive clarity
Relief of neurological distress
Reduced anxiety or depression
Improved social interactions
Improved strength, vitality, vigor, and endurance

### Supplementary Table S1

| **Patient Characteristics ($n$ = 89)** | **Recovered Convalescent ($n$ = 33)** | **Long COVID ($n$ = 56)** |
| --- | --- | --- |
| **Demographic Parameters** | | |
| Age median | 50.1 (23-84) | 53.4 (29-87) |
| Gender (Male/Female) | 20 (70%) / 13 (39%) | 33 (59%) / 23 (41%) |
| Race (% White/non-White) | 21 (64%) / 12 (36%) | 29 (52%) / 26 (46%) |
| **Clinical Parameters** | | |
| Number of times re-infected with SARS-CoV-2 (range) | 1-3 | 1-4 |
| Time from first COVID disease (range in days) | 252-1498 | 215-1824 |
| Number of times vaccinated with COVID vaccine (range) | 1-6 | 1-6 |
| Time from last COVID vaccination (range in days) | 443-1474 | 277-1613 |
| **Comorbidities** | | |
| Stroke | 3 (9%) | 8 (14%) |
| Dementia | 2 (7%) | 7 (13%) |
| Mental Health Disorder | 1 (3%) | 10 (18%) |
| Fibromyalgia | 4 (12%) | 1 (2%) |
| Myalgic encephalometric/Chronic Fatigue Syndrome (ME/CFS) | 1 (3%) | 11 (20%) |
| Neurological condition (Psychiatric, Depression, Seizures) | 3 (9%) | 17 (30%) |
| Asthma | 1 (3%) | 6 (11%) |
| Cardiovascular Disease | 6 (18%) | 18 (32%) |
| Postural Orthostatic Tachycardia Syndrome (POTS) | 1 (3%) | 7 (13%) |
| Rheumatologic | 1 (3%) | 3 (5%) |
| Liver Disease | 6 (18%) | 14 (25%) |
| Obesity | 4 (12%) | 13 (23%) |
| Diabetes | 5 (15%) | 11 (20%) |
| Kidney Disease | 6 (18%) | 16 (29%) |
| Ophthalmological Disorders | 3 (9%) | 7 (13%) |
| Endocrinal disorders | 1 (3%) | 12 (21%) |
| Gastrointestinal disorders | 7 (21%) | 13 (23%) |

### Supplementary Table S2

| Patient Characteristics ($n$ = 52) | Recovered Convalescent ($n$ = 29) | Long COVID ($n$ = 23) |
| --- | --- | --- |
| **Demographic Parameters** | | |
| Age median | 46.3 (27-82) | 51.6 (32-88) |
| Gender (Male/Female) | 18/11 (62% / 38%) | 10/13 (43% / 57%) |
| Race (% White/non-White) | 16/13 (55% / 45%) | 9/14 (39% / 61%) |
| **Clinical Parameters** | | |
| Number of times re-infected with SARS-CoV-2 (range) | 1-3 | 1-5 |
| Time from first COVID disease (range in days) | 277-1786 | 235-1662 |
| Number of times vaccinated with COVID vaccine (range) | 1-6 | 1-7 |
| Time from last COVID vaccination (range in days) | 488-1524 | 211-1561 |
| **Comorbidities** | | |
| Stroke | 2 (7%) | 6 (26%) |
| Dementia | 1 (3%) | 4 (17%) |
| Mental Health Disorder | 0 (0%) | 5 (22%) |
| Fibromyalgia | 2 (7%) | 0 (0%) |
| Myalgic encephalometric/Chronic Fatigue Syndrome (ME/CFS) | 1 (3%) | 4 (17%) |
| Neurological condition (Psychiatric, Depression, Seizures) | 2 (7%) | 11 (48%) |
| Asthma | 0 (0%) | 2 (8%) |
| Cardiovascular Disease | 4 (14%) | 7 (30%) |
| Postural Orthostatic Tachycardia Syndrome (POTS) | 1 (3%) | 1 (4%) |
| Rheumatologic | 1 (3%) | 2 (8%) |
| Liver Disease | 4 (14%) | 6 (26%) |
| Obesity | 3 (10%) | 3 (13%) |
| Diabetes | 2 (7%) | 7 (30%) |
| Kidney Disease | 4 (14%) | 7 (30%) |
| Ophthalmological Disorders | 5 (17%) | 8 (34%) |
| Endocrinal disorders | 2 (7%) | 5 (22%) |
| Gastrointestinal disorders | 6 (21%) | 5 (22%) |
